# PRDM16 couples nuclear architecture to mitotic fidelity to preserve regenerative stromal progenitors

**DOI:** 10.64898/2026.12.18.774843

**Authors:** Guidi Alessandra, Menicucci Andrea, Fiorentini Valeria, Skafida Emilia, Bianconi Valeria, Polverino Federica, De Nicola Francesca, Goeman Frauke, Fanciulli Maurizio, Guarguaglini Giulia, Licursi Valerio, Peruzzi Giovanna, Mozzetta Chiara

## Abstract

The nuclear lamina provides structural support to the nucleus and organizes peripheral heterochromatin, but how its integrity is maintained during repeated proliferative stress, and whether its disruption compromises mitotic fidelity, remain poorly understood. Here, we identify PRDM16, a nuclear-envelope-associated chromatin regulator, as a determinant of nuclear integrity and mitotic fidelity in fibro-adipogenic progenitors (FAPs), the stromal cells that support skeletal-muscle regeneration. FAP-specific deletion of Prdm16 disrupts peripheral H3K9me2-marked heterochromatin and nuclear-lamina organization, increasing nuclear-envelope rupture during injury-induced expansion. Live-cell imaging reveals prolonged mitotic progression and defective cytokinesis, including delayed abscission and daughter-cell re-fusion. These defects are accompanied by polyploidization, chromosome-segregation errors and micronucleus formation, while PRDM16 depletion in human RPE1 cells recapitulates key mitotic defects. Repeated regenerative challenge is associated with persistent DNA-damage signalling and progressive FAP attrition, whereas prolonged Prdm16 loss is accompanied by an inflammatory, senescence-associated transcriptional state. These changes compromise muscle homeostasis and regeneration. Importantly, transplantation of Prdm16-proficient FAPs restores regenerative myofiber growth in Prdm16-deficient muscles. Together, our findings connect PRDM16-dependent peripheral chromatin–lamina organization with mitotic fidelity, revealing an essential contribution of nuclear architecture to genomic integrity and the long-term competence of tissue-resident progenitors.

## INTRODUCTION

The spatial organization of chromatin at the nuclear periphery is a conserved determinant of nuclear function. Nuclear architecture, and in particular the organization of chromatin at the nuclear lamina (NL), has emerged as a critical regulator of cell identity by anchoring repressive chromatin domains and limiting transcriptional plasticity ^1–3^. Lamina-associated domains (LADs) sequester lineage-inappropriate genes and contribute to the faithful propagation of cell identity during mitosis ^4–10^. Beyond its role in constraining lineage-inappropriate transcription, nuclear lamina integrity has also emerged as a determinant of genome stability: disruption of lamina–chromatin interactions and nuclear envelope architecture has been linked to chromosome mis-segregation, micronuclei formation and mitotic errors in dividing cells ^11–14^. Moreover, disruption of genome–NL interactions more broadly has been linked to heterochromatin instability, transcriptional noise, and senescence-like states in multiple stem and progenitor cell types ^15,16^. These two functions — safeguarding cell identity and safeguarding cell division — have largely been studied separately. The demand for both is greatest in tissue-resident progenitors, which are repeatedly driven into proliferation during tissue repair yet must retain lineage identity across successive divisions, and whether a common chromatin–NL mechanism meets both demands is unknown.

In skeletal muscle, fibro-adipogenic progenitors (FAPs) are the mesenchymal stromal cells that shape the regenerative niche, coordinating extracellular matrix remodeling, inflammatory resolution and support of muscle stem cells (MuSCs) ^17–21^. FAPs undergo massive expansion after each injury, and disruption of their identity or proliferative control results in fibro-adipogenic degeneration and loss of muscle function ^22–29^. They therefore face a recurrent proliferative demand while being required to remain transcriptionally constrained. Yet, whether NL organization actively safeguards mitotic fidelity and genomic integrity in stromal progenitors — and thereby protects them from the cumulative damage that accompanies repeated regeneration and aging — has not been addressed.

We previously identified PRDM16 as a key regulator of chromatin tethering at the nuclear lamina in FAPs, where it cooperates with the H3K9me2 methyltransferases G9a and GLP to organize LADs and restrict alternative lineage programs ^5^. Loss of PRDM16 disrupts peripheral heterochromatin organization and releases myogenic genes from lamina-associated repression, revealing a direct link between NL architecture and stromal cell fate control ^5^.

Earlier work had shown that combined depletion of Prdm3 and Prdm16 disrupts heterochromatic foci and the nuclear lamina in mouse fibroblasts ^30^, suggesting that PRDM proteins may contribute to nuclear envelope integrity beyond transcriptional control. These findings raised the possibility that PRDM16-mediated genome–NL interactions might also play a broader role in preserving nuclear integrity during cell division. Here, we tested the hypothesis that PRDM16 preserves stromal cell identity and regenerative competence by maintaining nuclear lamina integrity and mitotic fidelity. We show that loss of Prdm16 in FAPs disrupts peripheral heterochromatin and lamina organization and renders nuclei susceptible to nuclear-envelope rupture during injury-induced proliferation, causing prolonged mitotic progression, delayed abscission and re-fusion of prospective daughter cells, polyploidization, chromosome mis-segregation and micronuclei. Depletion of PRDM16 in human cells reproduces these nuclear and mitotic defects, indicating a cellular requirement that extends beyond the skeletal-muscle progenitor context. Upon repeated tissue damage, these defects are accompanied by persistent DNA-damage signaling and progressive FAP attrition with impaired regenerative capacity — a phenotype that can be rescued by transplantation of Prdm16-proficient FAPs. Together, our results identify a nuclear architecture–based mechanism that links chromatin tethering at the NL to mitotic fidelity and long-term competence of a tissue-resident stromal progenitor population.

## RESULTS

### Prdm16 preserves nuclear lamina integrity in FAPs during regeneration

We previously showed that Prdm16 tethers H3K9me2-marked heterochromatin to the nuclear lamina in FAPs ^5^. To determine whether Prdm16 functions as a stabilizer of nuclear lamina architecture in FAPs, we generated *Prdm16^Flox/Flox^;Pdgfrα^Cre-ERT/+^;R26^YFP^* animals (Prdm16cKO), enabling tamoxifen-inducible deletion of *Prdm16* specifically in PDGFRα^+^ FAPs, which become simultaneously lineage-traced by EYFP expression (**Fig. 1a**). FAPs were FACS-isolated as Lineage (CD45, CD31, Ter119)^neg^, a7integrin^neg^/Sca1^pos^/EYFP^pos^ (**Extended fig.1**), from Ctrl (*Pdgfrα^Cre-ERT/+^;R26^YFP^*) and Prdm16cKO mice under homeostatic conditions (-CTX) or five days after cardiotoxin-induced injury (+CTX), a time point corresponding to peak FAP proliferation ^21^ (**Fig. 1a**). qRT-PCR confirmed efficient down-regulation of *Prdm16* RNA levels in FAPs from Prdm16cKO muscles (FAPs^Prdm16cKO^), as compared to controls (FAPs^+/+^) (**Fig. 1b**). We next applied super-resolution microscopy to assess the architectural consequences of Prdm16 loss (**Fig. 1c**). Quantitative morphometric analysis of solidity, circularity and roundness ^31^ indicated substantial deformation of Prdm16-deficient nuclei (**Fig. 1d-f**). Notably, whereas FAPs⁺/⁺ retained a smooth and continuous nuclear lamina, FAPs^Prdm16cKO^ exhibited a high frequency of nuclear abnormalities (**Fig. 1c,g**). Further classification of these abnormalities revealed frequent invaginations, nuclear blebs and ruptures (**Fig. 1h**) - all features of defective nuclear lamina organization ^32–34^-whose frequency increased significantly only when FAPs were induced to proliferate upon CTX-induced injury (**Fig. 1h**). Consistent with impaired lamina integrity, Prdm16-deficient FAPs isolated from injured muscles also displayed discontinuous Lamin B staining and focal gaps along the nuclear rim (**Fig. 1i**). Because defects in nuclear lamina organization can increase susceptibility to transient nuclear envelope rupture, particularly in cells exposed to mechanical or replication-associated stress ^35^, we next assessed nuclear envelope stability using a cGAS–mCherry reporter (pCDH-cGAS-E225A/D227A-mCherry2-EF1-Puro) ^36^. Live-cell imaging revealed a marked increase in spontaneous nuclear envelope rupture events in Prdm16-deficient FAPs compared with FAPs^+/+^ isolated from regenerating muscles (**Fig. 1j,k**). Together, these findings indicate that injury-induced proliferative activation exposes a latent structural vulnerability of the nuclear lamina caused by Prdm16 loss.

**Fig. 1.**
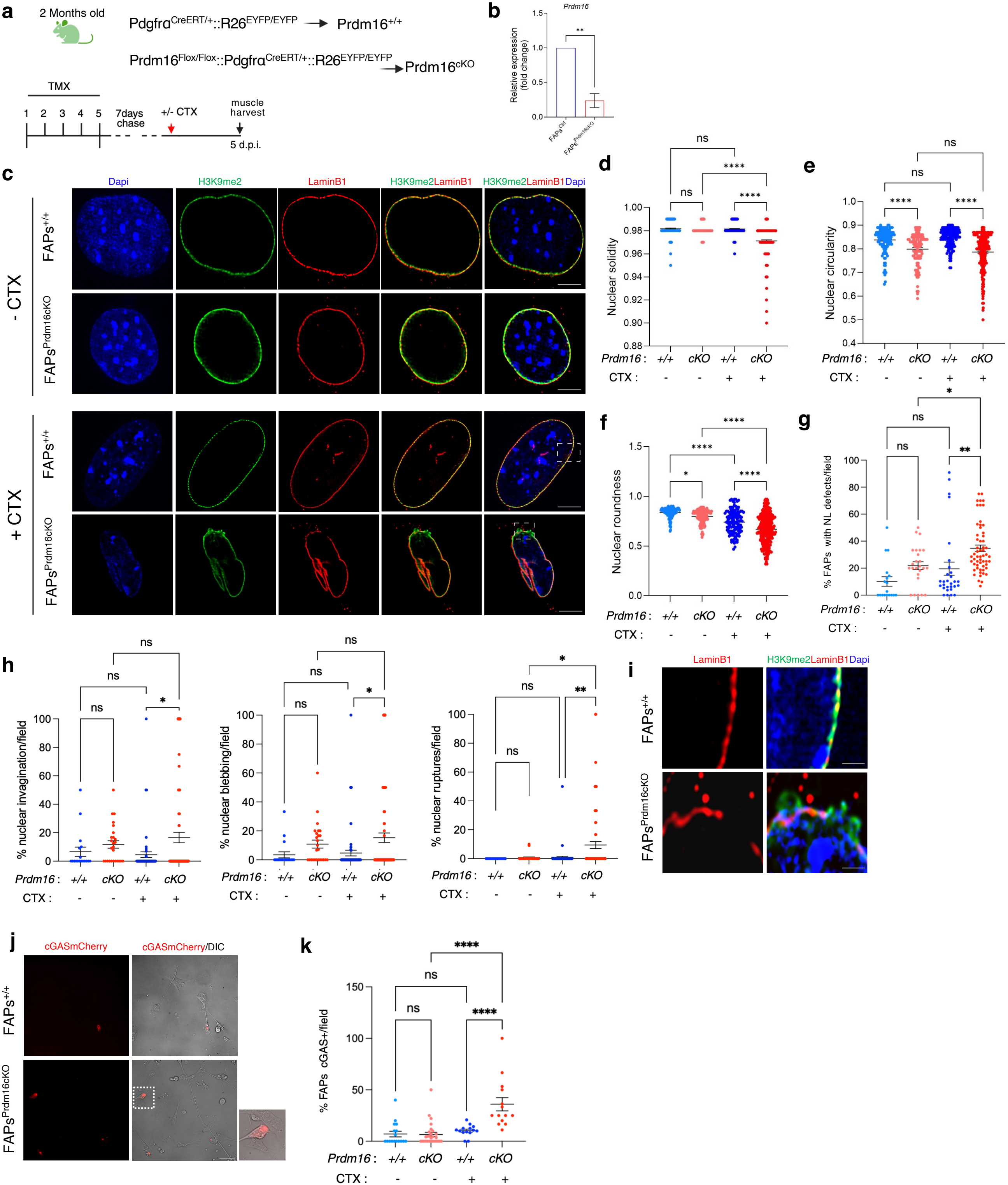
Prdm16 preserves nuclear lamina integrity in FAPs during regeneration. **a)** Schematic representation of the experimental design used to conditionally delete Prdm16 in fibro-adipogenic progenitors (FAPs). All mice received tamoxifen (TMX) for five consecutive days to induce Cre-mediated recombination. Seven days after the final TMX administration, mice were either subjected to cardiotoxin-induced muscle injury (+CTX) or left uninjured (−CTX). FAPs were isolated five days after injury (5 dpi). **b)** qRT-PCR analysis and relative quantification of Prdm16 mRNA levels in FAPs isolated from Prdm16^cKO^ mice (FAPs^Prdm16cKO^) as compared to those isolated from Prdm16^+/+^ (FAPs^+/+^) at 5 dpi. Histograms show relative expression from n=3 biological replicates (mean +/- sem). Statistics: unpaired t-test: ** p<0.01. **c)** Representative images of super-resolution microscopy analysis of immunofluorescence staining for LaminB1 (red), H3K9me2 (green), Dapi (Blue) on nuclei of FAPs^+/+^ and FAPs^Prdm16cKO^ isolated from uninjured (-CTX) and 5 dpi (+CTX) muscles. Scale bar, 5μm. **d-f** Quantification of nuclear shape parameters: solidity (d), circularity (e) and roundness (f), on FAPs^+/+^ (-CTX: n=129; +CTX: n=128) and Prdm16^cKO^ (-CTX: n=112; +CTX: n=289) derived from n=3 biological replicates. Statistics by One-way Anova: ** p<0.01. **g)** Quantification of the percentage of cells showing nuclear lamina (NL) defects on the experiments shown in (c). Data derive from n=3 biological replicates (FAPs^+/+^: -CTX (n=171), +CTX (n=569); Prdm16^cKO^: - CTX (n=206), +CTX (n=1206)) and are shown as the percentage of FAPs with NL defects *per* field. Statistics by One-way Anova: ** p<0.01. **h)** Quantification of different types of Lamin-B associated defects such as invagination, blebbing, and rupture in FAPs+/+ and FAPs^Prdm16cKO^ isolated from uninjured (-CTX) and 5 dpi (+CTX) muscles Data derive from n=3 biological replicates (FAPs+/+: - CTX (n=171), +CTX (n=176); Prdm16cKO: - CTX (n=206), +CTX (n=184)) and are shown as the percentage of FAPs with NL defects per field. Statistics by One-way Anova: ** p<0.01. **i)** Magnification of the insets (white rectangles) shown in (c). Scale bar, 1 μm. **j)** Representative images from live samples of cGAS–mCherry-expressing FAPs^+/+^ and FAPs^Prdm16cKO^ isolated from muscles 5 dpi. Transient recruitment of the catalytically inactive cGAS–mCherry reporter (pCDH-cGAS-E225A/D227A-mCherry2-EF1-Puro) to exposed chromatin was used to identify spontaneous nuclear-envelope rupture events. Magnification square highlights the accumulation of cGAS–mCherry. Scale bar, 20 μm **k)** Quantification of the experiment shown in (j), expressed as the percentage of FAPs displaying at least one cGAS–mCherry-positive nuclear-envelope rupture event per field. Data were obtained from two independent biological replicates. The total numbers of cells analyzed were: FAPs^+/+^, −CTX, *n* = 157; FAPs^+/+^, +CTX, *n* = 253; FAPs^Prdm16cKO^, −CTX, *n* = 512; and FAPs^Prdm16cKO^, +CTX, *n* = 103. Statistical significance assessed by One-way Anova: **** p<0.0001.

The unexpected link between Prdm16 and NL stability prompted us to examine whether such function might be conserved in other cell types. We therefore examined the consequences of PRDM16 depletion in hTERT-RPE1 cells, a human diploid line expressing high PRDM16 levels (**Extended fig. 2a**). Acute siRNA-mediated knockdown (**Extended fig. 2b**) confirmed that PRDM16 is required for peripheral positioning of H3K9me2-marked heterochromatin ^5^. Indeed, while *siSCR* cells displayed a sharp peripheral H3K9me2 signal, *PRDM16*-depleted cells showed a significant redistribution of H3K9me2 toward the nuclear interior (**Extended fig. 2c, d**). At this early time point (72 h), Lamin B staining did not yet reveal overt NL defects (**Extended fig. 2e, f**), suggesting that PRDM16 primarily controls heterochromatin tethering and that NL abnormalities arise as a downstream consequence. To capture the temporal sequence of events, we used a doxycycline-inducible shPRDM16 system (**Extended fig. 2g, h**). Importantly, we confirmed that persistent PRDM16 depletion led to H3K9me2-marked peripheral heterochromatin dispersion within the nuclear interior (**Extended fig. 2i, j**) and display, in addition, accumulation of NL abnormalities, predominantly invaginations (**Extended fig. 2k, l**).

Together, these findings identify a conserved role for Prdm16 in maintaining NL integrity and anchoring heterochromatin at the nuclear periphery, reinforcing the causal link between peripheral heterochromatin tethering and lamina stability established by recent studies ^37–39^.

### Prdm16 preserves FAPs mitotic fidelity

The observation that abnormalities in nuclear architecture emerged in FAPs^Prdm16cKO^ particularly following proliferative activation, such that induced by muscle injury (**Fig. 1**), prompted us to investigate whether PRDM16 might be required to preserve mitotic fidelity. To address this possibility, we performed live-cell imaging to monitor the progression of individual FAPs through mitosis (**Fig. 2a**). Prdm16-deficient FAPs exhibited a significantly longer mitotic duration than control cells (**Fig. 2b**). In agreement with this observation, a higher proportion of FAPs^Prdm16cKO^ stained positive for the mitotic marker phospho-H3S10 (**Fig. 2c,d**), consistent with an accumulation of cells in mitosis. A detailed examination of the individual mitotic stages revealed that this delay was largely confined to cytokinesis, whereas the preceding phases occurred with comparable kinetics in Prdm16-deficient and control cells (**Fig. 2e**). In particular, FAPs^Prdm16cKO^ required substantially longer time to complete abscission of the intercellular bridge than FAPs^+/+^ (**Fig. 2e**), suggesting a specific requirement for PRDM16 in the successful execution of cytokinesis and mitotic completion.

**Figure 2.**
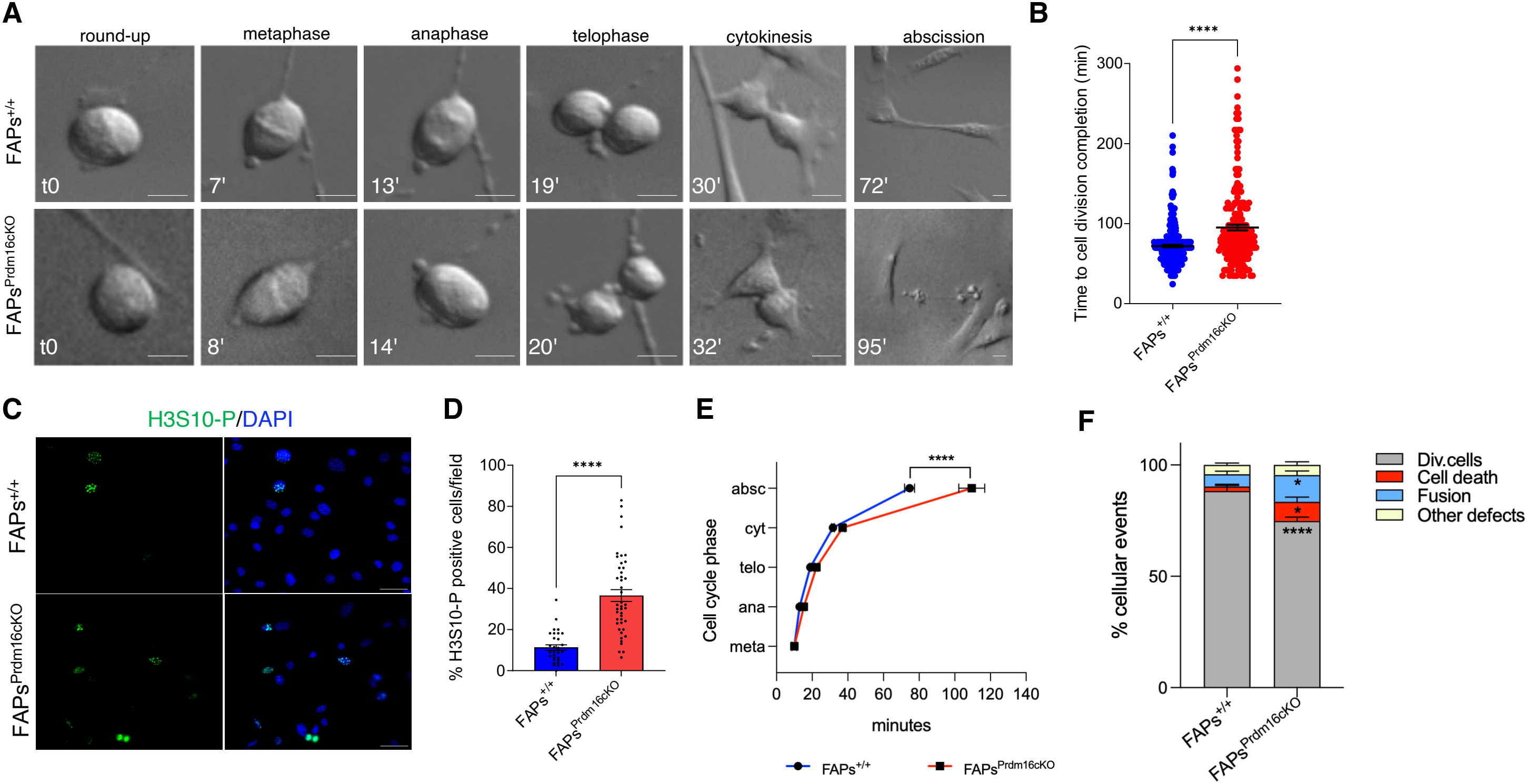
Prdm16 loss impairs mitotic progression and cytokinesis in proliferating FAPs. **A)** Representative time-lapse DIC images of control (FAPs^+/+^) and Prdm16-deficient (FAPs^Prdm16cKO^) FAPs isolated from regenerating muscles five days after cardiotoxin-induced injury (5 dpi). Individual cells were followed over a 24 hours time course, and the duration of the indicated mitotic phases is reported. Scale bar, 10 μm. **B)** Quantification of the total duration of mitosis (from round-up to evidence of abscission) among cells that successfully completed division in the experiment shown in (A). Data were obtained from two independent biological replicates; total cells analyzed: FAPs^+/+^, n= 543; FAPs^Prdm16cKO^, n= 256. Statistical analysis was performed using unpaired *t*-test: **** p<0.0001. **C)** Representative immunofluorescence images of phospho-histone H3 Ser10 (H3S10-P, green) and DAPI (blue) in FAPs isolated at 5 dpi. Scale bar, 20μm. **D)** Quantification of H3S10-P-positive cells in the experiment shown in (C). Data are expressed as the percentage of H3S10-P-positive cells and were obtained from three independent biological replicates; total cells analyzed: FAPs^+/+^, n=733; FAPs^Prdm16cKO^, n=189. Statistical significance was assessed by two-tailed unpaired *t*-test; ****P < 0.0001.**E)** Quantification of the duration of individual mitotic phases in FAPs that successfully completed division. Data were obtained from two independent biological replicates; total cells analyzed: FAPs^+/+^, n= 258; FAPs^Prdm16cKO^, n= 264. Statistical analysis was performed using two-way ANOVA: **** p<0.0001 * p<0.05. **F)** Distribution of cell fates observed during live-cell imaging, including successful division (grey), cell death or membrane blebbing (red), and cytokinesis failure with re-fusion of the prospective daughter cells (blue). Data were obtained from two independent biological replicates; total cells analyzed: FAPs^+/+^, n= 527; FAPs^Prdm16cKO^, n= 308.

Tracking individual cells throughout the 48-hour imaging period further exposed the severity of this defect. The proportion of FAPs^Prdm16cKO^ cells that successfully completed mitosis was significantly lower than FAPs^+/+^ (**Fig. 2f**, grey bar). Among the Prdm16-deficient FAPs that failed to divide successfully, we observed a markedly increased incidence of cell death accompanied by membrane blebbing (**Fig. 2f**, red bar, **Supplementary Video 1**). An even larger fraction initiated cytokinesis but failed to complete it, resulting in the re-fusion of the nascent daughter cells (**Fig. 2f**, light blue bar; **Supplementary Video 2**). Together, these findings indicate that PRDM16 loss compromises the completion of cytokinesis and reduces the ability of proliferating FAPs to generate viable daughter cells.

To determine whether this phenotype was restricted to FAPs or reflected a broader requirement for PRDM16 during cell division, we performed complementary experiments in hTERT-RPE1 cells carrying a doxycycline-inducible shRNA against *PRDM16*. Cells treated with doxycycline to induce PRDM16 depletion were compared with untreated control cells. Consistent with the results obtained in FAPs, cell-cycle analysis of propidium iodide-stained cells showed that PRDM16 depletion reduced the proportion of cells in G1 while increasing the fractions of cells in S and G2/M phases (**Extended fig. 3a, b**).

We next used a quantitative holographic imaging system, allowing unambiguous scoring of subtle division defects in synchronized cells after mitotic shake-off, to examine mitotic progression in hTERT-RPE1 cells. To this end, cells were synchronized using an overnight treatment with RO-3306, followed by a 2-hour nocodazole treatment. Mitotic cells were subsequently collected by shake-off, replated in drugs-free medium and monitored by live imaging (**Extended fig. 3c**).

This analysis revealed an even more pronounced mitotic defect following PRDM16 depletion. While 91% of control cells completed mitosis successfully, only 7% of PRDM16-depleted cells underwent an apparently normal division (**Extended fig. 3d**, green sector; **Supplementary Video 3**, green arrows). Instead, 22.2% of PRDM16-depleted cells re-adhered without dividing (**Extended fig. 3f** yellow sector; **Supplementary Video 4,** yellow arrow) whereas 23.2% remained persistently rounded and failed to progress through mitosis (**Extended fig. 3d**, orange sector; **Supplementary Video 4,** orange arrow). Most frequently, PRDM16-depleted cells initiated division and formed two prospective daughter cells but subsequently underwent daughter-cell re-fusion because of defective cytokinesis completion (47%; **Extended fig. 3d**; red slice **Supplementary Video 4,** red arrow).

To dissect this further, we examined mitotic progression following acute PRDM16 depletion by fixed-cell immunofluorescence for CREST (a marker of kinetochores, used to visualize chromosome position and segregation ^40^) and α-tubulin, allowing us to score chromosome alignment, spindle organization and cytokinesis defects individually. Cells were synchronized as described above and fixed at 40 min after release in drugs-free medium for analysis (**Extended fig. 3e**). Nearly 70% of *siPRDM16* cells displayed mitotic abnormalities, compared with *siCTR* controls (**Extended fig. 3f**). These defects included chromosome misalignment at metaphase, lagging chromosomes and multipolar spindle configurations ^41^ (**Extended fig. 3g**), reinforcing the idea that PRDM16 ablation predisposes to mitotic defects. Together, these findings establish a conserved requirement for PRDM16 in mitotic fidelity, with abnormalities arising during chromosome alignment and spindle organization and culminating in defective cytokinesis.

### Prdm16 loss induces genomic instability in FAPs

Because cytokinesis failure can generate tetraploid progeny and trigger chromosome segregation errors ^42^, we next investigated whether the mitotic defects caused by Prdm16 loss translated into genomic instability in proliferating FAPs. We focused on FAPs isolated from regenerating muscles at 5 days after cardiotoxin injury, a stage at which these cells are actively expanding in response to tissue damage and in which we observed the major defects in nuclear architecture (**Fig. 1**).

Bright-field examination (**Extended fig. 4a**) and immunofluorescence for α-tubulin and DAPI (**Fig. 3a**) revealed a significant higher number of bi-nucleated cells in FAPs^Prdm16cKO^, as compared to FAPs^+/+^(**Fig. 3b**). This phenotype was consistent with the daughter-cell re-fusion events observed by live-cell imaging and suggested that unsuccessful cytokinesis produces persistent alterations in ploidy rather than simply delaying cell division. Accordingly, flow-cytometric analysis of propidium iodide-stained cells revealed a significantly larger fraction of FAPs^Prdm16cKO^ with a DNA content exceeding the normal diploid cell-cycle range, as compared to FAPs^+/+^ (**Extended fig. 4b, c**), further supporting the accumulation of polyploid cells following Prdm16 loss.

**Figure 3.**
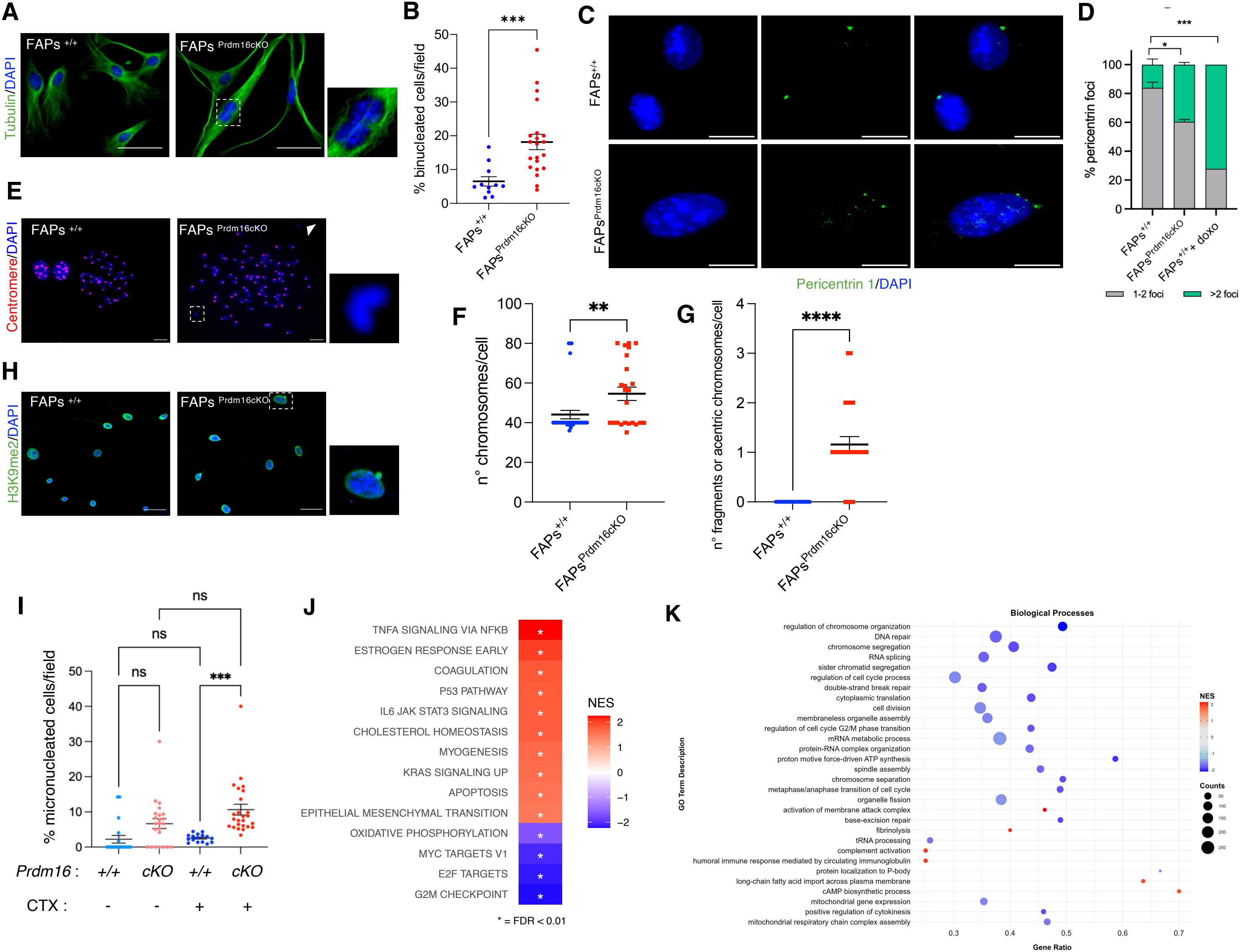
Prdm16 loss induces genomic instability in FAPs during regeneration. **A)** Representative immunofluorescence images for α-tubulin and DAPI showing binucleated FAPs^Prdm16cKO^ isolated from regenerating muscles 5 days after cardiotoxin injury (+CTX). Scale bar, 20 μm. **B)** Quantification of the experiment shown in (A), expressed as the percentage of binucleated FAPs *per field*. Data were obtained from three independent biological replicates; total cells analyzed: FAPs^+/+^, *n* = 649; FAPs^Prdm16cKO^, *n* = 424. Unpaired *t*-test; **P < 0.01. **C)** Representative immunofluorescence images for pericentrin (green) and DAPI (blue). FAPs^+/+^ cells treated ex-vivo with doxorubicin (+ Doxo) were used as positive control. Scale bar, 5 μm. **D)** Quantification of cells containing one to two or more than two pericentrin-positive foci in FAPs^+/+^ and FAPs^Prdm16cKO^. Data were obtained from two independent biological replicates; total cells analyzed: FAPs^+/+^, *n* = 138; FAPs^Prdm16cKO^, *n* = 97. Statistical significance was assessed by two-way ANOVA; *P < 0.05, ***P < 0.001. **E)** Representative mitotic chromosome spreads from FAPs isolated from regenerating muscles at 5 dpi, stained with DAPI (blue) and a pan-centromeric FISH probe (red). White arrows indicate chromosome fragments. The dashed box showed the region enlarged in the inset. Scale bar, 5 μm. **F-G)** Quantification of chromosome number (F) and number of chromosome fragments (or acentric chromosomes) (G) per metaphase spread. Data were obtained from two independent biological replicates; metaphases analyzed: FAPs^+/+^, *n* = 40; FAPs^Prdm16cKO^, *n* = 31. Statistics: unpaired t test ***P < 0.001, * P<0.05. **H)** Representative immunofluorescence images for H3K9me2 (green) and DAPI (blue) highlighting micronuclei (white arrows) in FAPs^+/+^ and FAPs^Prdm16cKO^, isolated from muscles at 5dpi. Scale bar, 50 μm. **I)** Quantification of micronucleus-positive FAPs *per* field under homeostatic (−CTX) and regenerative (+CTX) conditions. Data were obtained from three independent biological replicates; total cells analyzed: FAPs+/+, −CTX, n = 171; +CTX, n = 569; FAPsPrdm16cKO, −CTX, n = 206; +CTX, n = 1,206. Statistics: one-way Anova ***P < 0.001. **J)** RNA-seq followed by GSEA. Heatmap showing normalized enrichment scores (NES) for MSigDB Hallmark gene sets significantly enriched in FAPs^Prdm16cKO^ versus FAPs^+/+^, isolated at 5 d.p.i. Red indicates positive enrichment, blue indicates negative enrichment. Asterisks denote gene sets with FDR < 0.01. n = 3 biological replicates per genotype. **K)** Dot plot of significantly enriched Gene Ontology (Biological Process) terms among genes differentially expressed between FAPs^Prdm16cKO^ and FAPs^+/+^, ranked by statistical significance. Dot size indicates the number of genes (counts) annotated to each term; color indicates normalized enrichment score (NES), with red denoting positive and blue denoting negative enrichment. Gene ratio (x-axis) indicates the proportion of genes in each term relative to the total gene set

Cytokinesis failure and tetraploidization are frequently accompanied by abnormalities in centrosomes number, which can compromise spindle organization during subsequent cell divisions ^43^. We therefore examined centrosome organization by staining for pericentrin. FAPs^Prdm16cKO^ displayed a higher frequency of cells containing supernumerary pericentrin-positive foci than control FAPs (**Fig. 3c,d**), consistent with centrosome amplification or fragmentation. These abnormalities provide a potential basis for defective spindle organization and chromosome mis-segregation in proliferating Prdm16-deficient cells. We next asked whether these defects were accompanied by abnormalities in chromosome number and integrity. To address this, we performed mitotic chromosome spreads combined with a pan-centromeric FISH probe on FAPs isolated from injured muscles (**Fig. 3e**). Whereas FAPs^+/+^ generally retained a chromosome complement close to the expected diploid number, FAPs^Prdm16cKO^ displayed greater variability in chromosome number, indicative of increased aneuploidy and chromosome mis-segregation (**Fig. 3f**). In addition, chromosome fragments were detected more frequently in FAPs^Prdm16cKO^ (**Fig. 3g**), revealing that Prdm16 loss affects not only chromosome segregation but also chromosome integrity.

We next examined the presence of micronuclei, which commonly arise from lagging chromosomes or acentric chromosome fragments that fail to be incorporated into the primary daughter nuclei at mitotic exit ^14^. Immunofluorescence analysis identified micronuclei in both control and Prdm16-deficient FAPs, but their frequency was markedly increased in FAPs^Prdm16cKO^ isolated from regenerating muscles (**Fig. 3h,i**). Notably, no significant difference was observed between genotypes in FAPs obtained from uninjured muscles. Thus, as previously observed for the abnormalities in nuclear architecture, the genomic consequences of Prdm16 loss became evident primarily when FAPs were induced to proliferate in response to muscle damage. This phenotype was conserved beyond the FAP lineage, as micronuclei frequency was similarly increased in hTERT-RPE1 cells upon doxycycline-induced PRDM16 depletion compared with uninduced control (**Extended fig. 4d, e**).

To obtain an independent molecular correlate of this phenotype, we performed transcriptomic profiling of FAPs isolated at the same regenerative stage. Gene-set enrichment analysis using the Hallmark collection identified negative enrichment of G2M checkpoint, E2F-target, MYC-target and oxidative phosphorylation programs in Prdm16-deficient FAPs, alongside positive enrichment of p53, TNFα/NF-κB and IL6/JAK/STAT3 signaling, myogenesis and epithelial-mesenchymal transition programs, among all significantly affected gene sets (**Fig. 3j**). Unbiased analysis of Gene Ontology biological processes, ranked by statistical significance, provided a more granular, independent confirmation of the phenotypes described above: terms related to chromosome segregation, sister chromatid segregation, spindle assembly, the metaphase/anaphase transition, DNA repair and cytokinesis were among the most significant downregulated processes in Prdm16-deficient FAPs, while terms associated with complement activation and humoral immune responses were among the significant upregulated processes (**Fig. 3k**). These transcriptomic signatures thus corroborate, at a molecular level, the mitotic and genomic instability phenotypes observed directly by imaging, while also revealing an early inflammatory transcriptional signature.

### Prdm16 depletion induces accumulation of DNA damage in FAPs after multiple muscle injury

The findings obtained after a single muscle injury indicated that Prdm16-deficient FAPs fail to complete mitosis faithfully and consequently accumulate centrosomal abnormalities, chromosome-number alterations, chromosome fragments and micronuclei. We therefore reasoned that repeated rounds of regenerative activation might exacerbate these defects, ultimately leading to persistent DNA damage and compromising the maintenance of the FAP pool.

To test this hypothesis, Prdm16^+/+^ and Prdm16^FAPscKO^ mice were subjected to three consecutive cardiotoxin-induced muscle injuries at 14-day intervals and muscles were collected 14 days after the final injury to assess the consequences of repeated proliferative challenge on FAPs in vivo (**Fig. 4a**).

**Figure 4.**
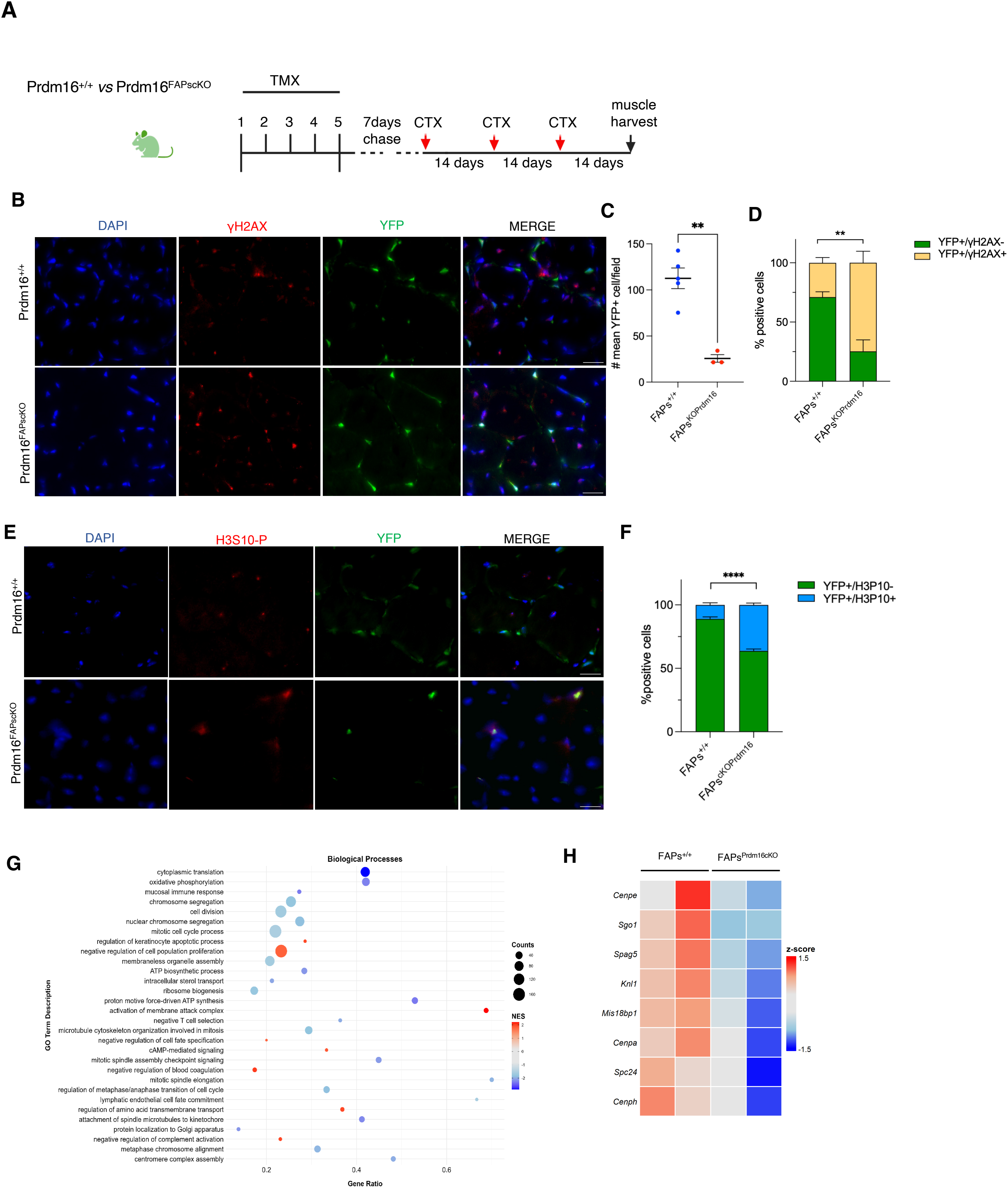
Repeated regenerative challenge amplifies mitotic instability and drives FAP depletion following Prdm16 loss. **A)** Schematic overview of the repeated-injury paradigm. Prdm16^+/+^ and Prdm16^FAPscKO^ mice received tamoxifen (TMX) for five consecutive days to induce recombination, followed by three consecutive cardiotoxin (CTX)-induced muscle injuries administered at 14-day intervals. Tibialis anterior (TA) muscles were collected 14 days after the final injury to assess the cumulative consequences of repeated regenerative activation. **B)** Representative immunofluorescence images of YFP+ FAPs (green), γH2AX (red), and DAPI (blue) in TA muscles from Prdm16^+/+^ and Prdm16^FAPscKO^ mice subjected to the repeated-injury regimen. Scale bar, 20 μm. **C-D)** Quantification of FAP abundance (C) and γH2AX-positive FAPs (D) in the experiment shown in (B). Data were obtained from Prdm16^+/+^ (*n* = 4 mice) and Prdm16^FAPscKO^ (*n* = 3 mice). Statistical significance was assessed by two-tailed *t*-test for FAP abundance (**P < 0.01) and by two-way ANOVA for γH2AX positivity (**P < 0.01). **E)** Representative immunofluorescence images of YFP+ FAPs (green), phospho-histone H3 Ser10 (H3S10-P; red), and DAPI (blue) in TA muscles from Prdm16^+/+^ and Prdm16^FAPscKO^ mice after repeated injury as in (A). Scale bar, 20 μm. **F)** Quantification of H3S10-P-positive cells within the YFP+ FAP compartment. Data were obtained from Prdm16^+/+^ (*n* = 4 mice) and Prdm16^FAPscKO^ (*n* = 3 mice). Statistical significance was assessed by two-way ANOVA ****p <0.0001. **G)** Bubble chart of Gene Ontology (GO) enrichment analysis of differentially expressed genes in FAPs^Prdm16cKO^ vs FAPs^+/+^, isolated following the repeated-injury regimen depicted in (A). Top-statistically significant terms are shown. FDR qvalue < 0.2 **H)** Heatmap showing down-regulation of core genes involved in kinetochore organization/spindle attachment/metaphase alignment.

Immunofluorescence analysis of muscle sections revealed a marked reduction in the number of YFP+ (PDGFRα+) FAPs in Prdm16^FAPscKO^ muscles compared with controls (**Fig. 4b**,c). Moreover, among the remaining Prdm16-deficient FAPs, a consistently higher percentage was also positive for γH2AX staining, as compared to FAPs from control mice (**Fig. 4d**). Thus, repeated regenerative activation did not merely amplify the genomic abnormalities observed after a single injury, but was associated with the progressive loss of FAPs carrying evidence of persistent genomic stress.

We next asked whether mitotic defects remained detectable after repeated injury. Staining for phospho-histone H3 at serine 10 revealed a significantly higher proportion of H3S10ph-positive cells among the residual YFP+ FAPs in Prdm16^FAPscKO^ muscles than in Prdm16^+/+^ (**Fig. 4e,f**). Given the concurrent reduction in FAP number, this enrichment more likely reflects persistence of delayed or defective mitotic progression — consistent with the prolonged mitotic duration and H3S10ph accumulation already observed after a single injury — than a general increase in proliferative activity.

To determine whether these cellular abnormalities were accompanied by a persistent molecular signature, we performed RNA-sequencing on FAPs isolated following the repeated-injury regimen. Gene Ontology analysis of differentially expressed genes revealed a striking over-representation of processes involved in mitotic chromosome control, including spindle microtubule attachment to kinetochores, metaphase chromosome alignment, chromosome segregation, and kinetochore organization (**Fig. 4g**). Analysis of the downregulated transcriptional component showed that this signature was driven by coordinated reduction of genes involved in kinetochore assembly, spindle attachment and chromosome segregation, including *Cenpe*, *Sgo1*, *Spag5*, *Knl1*, *Mis18bp1*, *Cenpa*, *Spc24* and *Cenph (***Fig. 4h**), a repression that closely mirrored the chromosome-alignment, segregation and cytokinetic defects observed at the cellular level, and indicates a persistent loss of transcriptional programs required for faithful mitotic progression.

Collectively, these findings support a model in which repeated recruitment of Prdm16-deficient FAPs into the cell cycle progressively amplifies their mitotic defects, converting an acute phenotype into a persistent state of impaired mitotic competence, DNA damage and progressive FAP depletion — indicating that Prdm16 is required to preserve both genomic integrity and the long-term maintenance of the FAP compartment.

### Prdm16 loss reshapes the chromatin landscape of FAPs and impairs their signaling to the regenerative niche

To profile the chromatin consequences of sustained Prdm16 loss in FAPs at genome-wide resolution, we performed single-nucleus ATAC-seq (snATAC-seq) on hindlimb muscles from Prdm16^+/+^ and Prdm16^FAPscKO^ mice subjected to the repeated CTX-induced injury (3x-injured) regimen used above (**Fig. 4**). Following quality control filtering, a total of 21269 nuclei were retained across both conditions and integrated into a single dataset (**Extended fig. 5a, b**)

Consistently with previously published single-nucleus transcriptomic and chromatin accessibility atlases ^44–47^, we identified ten transcriptionally and chromatin-distinct nuclear populations, which we annotated based on accessibility at canonical marker loci (**Extended fig. 5c**) as myonuclei, myonuclei at the myotendinous junction (Myonuclei-MTJ), FAPs, a distinct Stem-FAPs population, muscle stem cells (MuSCs), tenocytes, adipocytes, mural cells, immune cells and endothelial cells (ECs) (**Fig. 5a**). All clusters were represented in both genotypes, indicating that Prdm16 loss does not grossly perturb the cellular composition of the regenerating niche captured by this approach (**Fig. 5b**).

**Figure 5.**
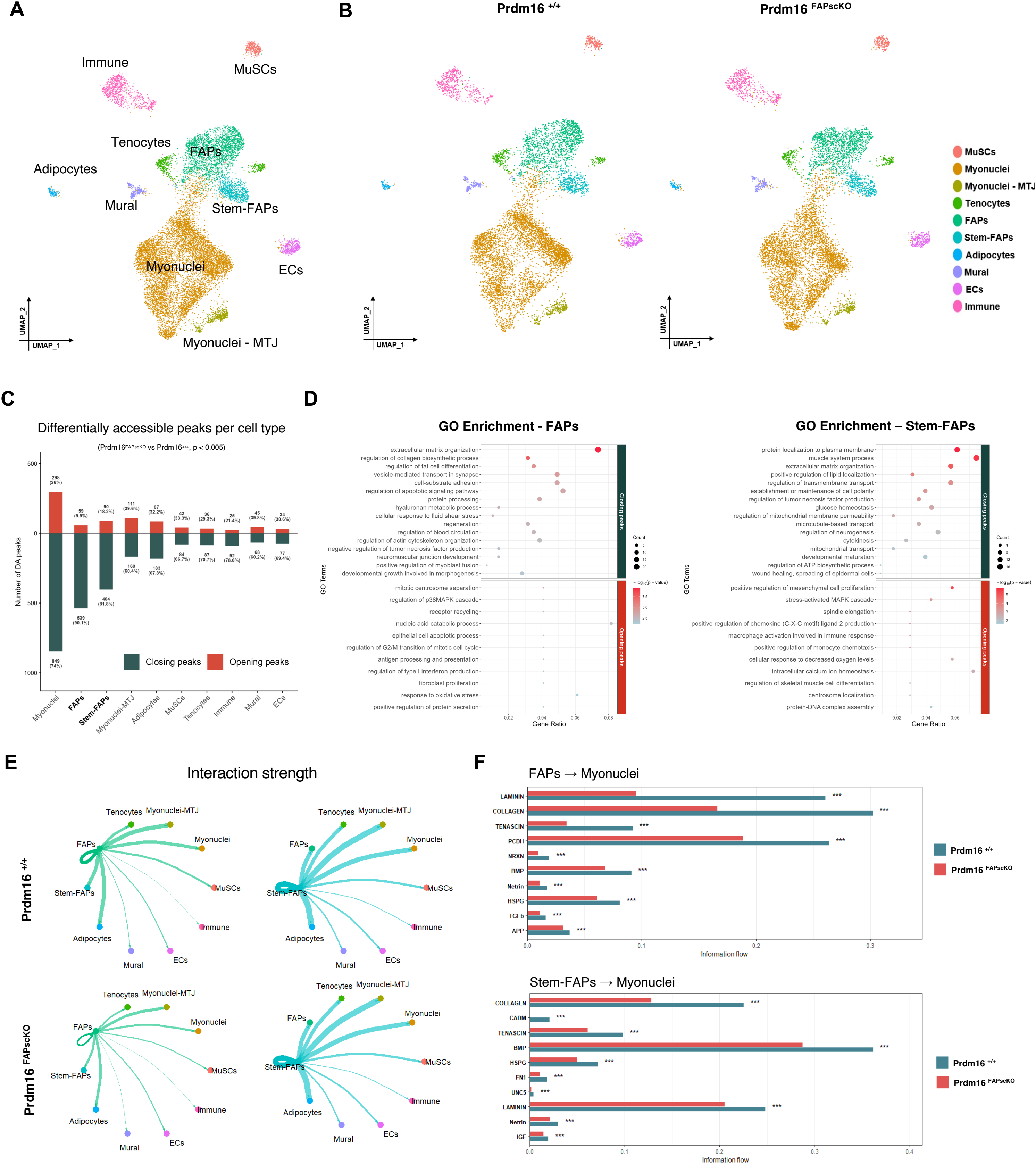
Prdm16 deletion in FAPs remodels chromatin accessibility and intercellular signalling in skeletal muscle. **A)** UMAP embedding of the integrated snATAC-seq dataset (n = 21269 nuclei) from Prdm16^+/+^and Prdm16^FAPscKO^ skeletal muscle, coloured by annotated cell type. **B)** UMAP split by genotype after random down sampling to equal nuclei numbers (n = 8244 nuclei per genotype), used for all downstream differential analyses. **C)** Number of differentially accessible (DA) chromatin peaks per cell type (Prdm16^FAPscKO^ vs Prdm16^+/+^; p < 0.005). Green: closing peaks (avg_log2FC < 0); Orange: opening peaks (avg_log2FC > 0). Percentages indicate the proportion of DA peaks in each direction per cell type. **D)** Gene Ontology (GO) enrichment of DA peaks in FAPs (left) and Stem-FAPs (right), using genes within 10 kb of each peak. Dot size reflects statistical significance (−log₁₀(q-value)) and the colour intensity reflects gene ratio. Green and orange shading separate chromatin-closing and chromatin-opening associated terms, respectively. **E)** CellChat circle plots of overall interaction strength in Prdm16^+/+^ (top) and Prdm16^FAPscKO^ (bottom), shown separately for FAPs (left) and Stem-FAPs (right) as sender populations. Edge width is proportional to interaction strength. **F)** Top signalling pathways from FAPs (top) and Stem-FAPs (bottom) to the myonuclei compartment (Myonuclei + Myonuclei-MTJ) in Prdm16^+/+^ and Prdm16^FAPscKO^. Cell–cell communication was inferred with CellChat using gene activity scores derived from chromatin accessibility as a proxy for gene expression. Pathways are ranked by combined absolute and relative information flow reduction in Prdm16^FAPscKO^. *** p < 0.001, permutation test.

We next asked how chromatin accessibility was remodeled by Prdm16 loss within each population by calling differentially accessible (DA) peaks between genotypes per cell type. Across all clusters, DA peaks were predominantly characterized by loss rather than gain of accessibility, consistent with a genome-wide trend toward chromatin closing. This asymmetry was most pronounced in myonuclei (849 closing vs 298 opening peaks, 74% closing) and, notably, in FAPs and Stem-FAPs, which displayed the highest proportion of closing peaks among stromal/progenitor populations (539 closing vs 59 opening, 90.1% closing in FAPs; 404 closing vs 90 opening, 81.8% closing in Stem-FAPs) (**Fig. 5c**).

To further resolve how these accessibility changes were distributed within the FAP compartment, we performed sub-clustering of FAPs and Stem-FAPs nuclei, which segregated into two transcriptionally distinct subclusters corresponding to the two populations (**Extended fig. 5d**). Both subpopulations occupied comparable regions of UMAP space in Prdm16^+/+^ and Prdm16^FAPscKO^ muscles (**Extended fig. 5e**), indicating that Prdm16 loss does not induce a global shift in FAP identity or the emergence of aberrant cell states. Rather, these findings suggest that the chromatin remodeling observed in Prdm16-deficient FAPs and Stem-FAPs affects discrete sets of regulatory regions within otherwise preserved cell states. Given that Prdm16 is deleted specifically in PDGFRα+ cells — encompassing both FAPs and Stem-FAPs — and that these two populations displayed the highest proportion of closing DA peaks among stromal and progenitor clusters (**Fig. 5c**), we focused subsequent gene ontology analysis on genes associated with DA peaks in these populations.

This analysis revealed strong enrichment for extracellular matrix organization, collagen biosynthesis, cell-substrate adhesion, regeneration, neuromuscular junction development and myoblast fusion among genes linked to closing peaks in FAPs (**Fig. 5d**), while closing peaks in Stem-FAPs were additionally enriched for cytokinesis and cell-polarity- and mitochondrial/metabolic-related terms, indicating that loss of accessibility in Prdm16-deficient FAPs and Stem-FAPs affects not only ECM- and adhesion-related loci, but also genes required for cytokinesis itself (**Fig. 5d**), consistent with the cytokinesis defects observed in Prdm16-deficient FAPs (**Fig. 2**). Conversely, genes associated with opening peaks in both FAPs and Stem-FAPs were enriched for cell-cycle- and centrosome-related terms and stress-activated MAPK signaling, together with inflammatory and immune-related categories — including interferon and antigen-presentation programs in FAPs, and chemokine production and macrophage/monocyte activation in Stem-FAPs (**Fig. 5d**). These accessibility changes thus mirror, at the chromatin level, the mitotic dysfunction and damage-associated inflammatory phenotype identified in Prdm16-deficient FAPs by complementary approaches.

Given the prominent remodeling of ECM- and adhesion-related loci, we asked whether Prdm16 loss also altered the predicted intercellular signaling capacity of FAPs and Stem-FAPs within the regenerating niche. Cell-cell communication analysis of outgoing signaling from FAPs and Stem-FAPs to the other identified populations revealed a general reduction in the number and strength of predicted interactions in Prdm16^FAPscKO^ muscles compared with controls (**Fig. 5e**). Ranking of all pairwise interaction strength changes confirmed that the most statistically significant alterations occurred predominantly between FAPs/Stem-FAPs and myonuclei, pointing to a disrupted FAP-myofiber signaling axis as a consequence of FAPs-specific Prdm16 loss (**Extended fig. 5f**). Consistent with this, ranking of individual signaling pathways by information flow confirmed a broad reduction in ECM- and adhesion-associated pathways - including laminin, collagen, tenascin and protocadherin (FAPs) and collagen, tenascin and fibronectin (Stem-FAPs) signaling — alongside altered growth factor and morphogen signaling (BMP, IGF, HSPG, netrin) (**Fig. 5f**).

Together, these data indicate that Prdm16 loss in FAPs is associated with widespread chromatin closing at loci controlling matrix production, cell adhesion and paracrine signaling, coupled with increased accessibility at cell-cycle and stress/inflammatory loci, providing a chromatin-level basis for the reduced ECM- and adhesion-associated signaling output of Prdm16-deficient FAPs within the regenerating niche.

### Long-term Prdm16 deletion in FAPS causes premature deterioration of muscle homeostasis and regeneration

Together, the accumulation of mitotic abnormalities and DNA damage after repeated injury and the chromatin-level erosion of ECM-, adhesion- and signaling-related loci accompanied by disrupted FAP-myofiber communication suggested that the cumulative dysfunction of Prdm16-deficient FAPs might eventually compromise their ability to support muscle tissue. We therefore asked whether sustained Prdm16 deletion in FAPs affected long-term muscle homeostasis and the capacity to respond to a subsequent regenerative challenge. To address this, Prdm16^+/+^ and Prdm16^FAPscKO^ mice were monitored for nine months following tamoxifen-induced recombination and were subsequently analyzed under basal conditions and following cardiotoxin-induced muscle injury (**Fig. 6a**).

**Figure 6.**
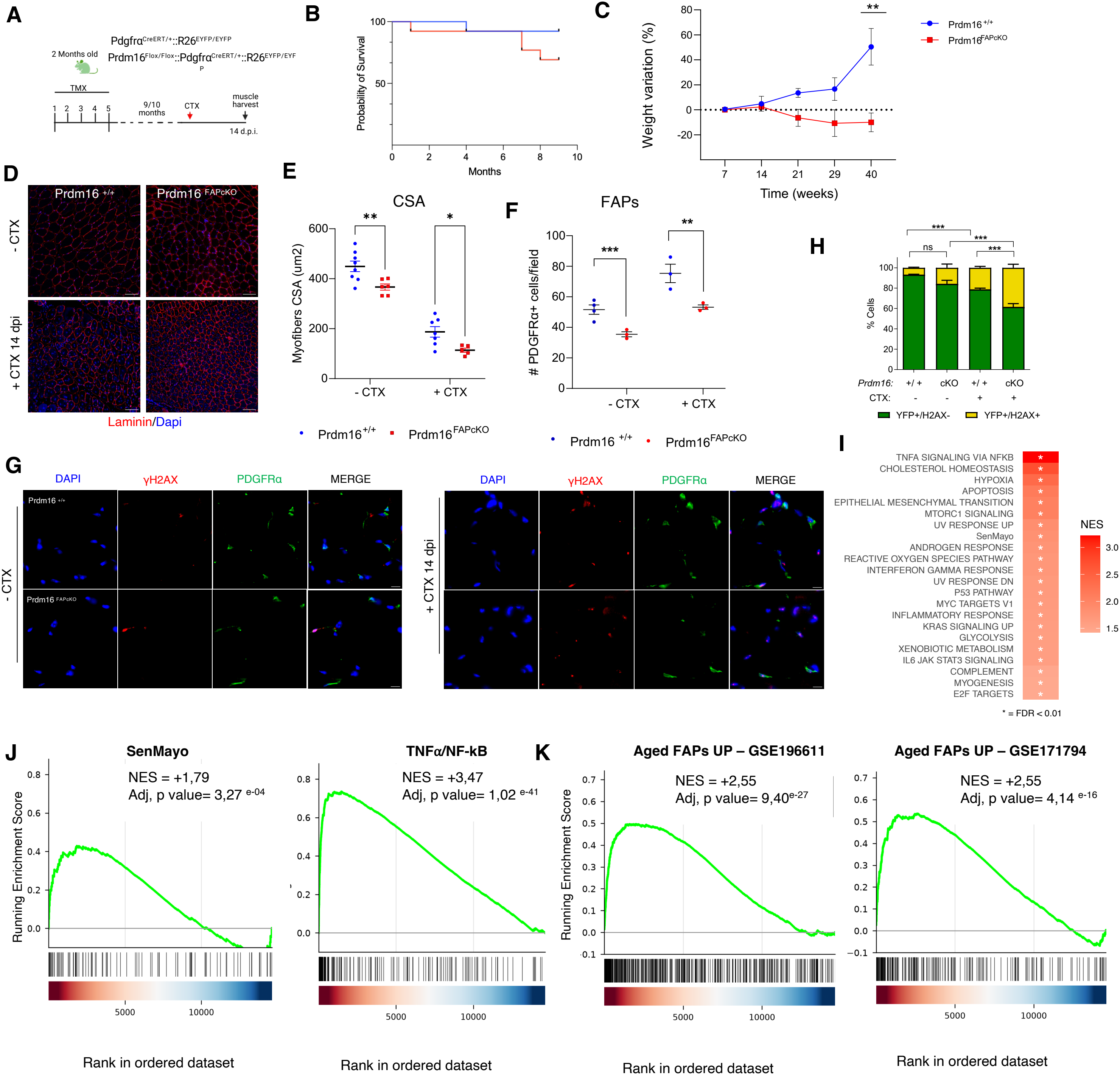
Long-term Prdm16 loss depletes the FAP pool and compromises muscle homeostasis and regenerative capacity. **A)** Schematic overview of the long-term experimental design. Following tamoxifen-induced recombination, Prdm16^+/+^ and Prdm16^FAPscKO^ mice were monitored for 9 months and subsequently analyzed under basal conditions (−CTX) or following cardiotoxin-induced muscle injury (+CTX). Muscles were collected 14 days after injury. **B-C)** Kaplan–Meier survival curve (B) and longitudinal changes in body weight (C) in Prdm16^+/+^ (*n* = 12) and Prdm16^FAPscKO^ (*n* = 9) mice during the 9-month follow-up. Data were obtained from three independent experimental cohorts. Body-weight analysis: two-way/repeated-measures ANOVA, *p< 0.005). **D)** Representative immunofluorescence images of Laminin (red) and DAPI (blue) on TA cryosections from Prdm16^+/+^ and Prdm16^FAPscKO^ mice under basal (−CTX) and regenerative (+CTX, 14 dpi) conditions. Scale bar, 100 μm. **E-F)** Quantification of myofiber cross-sectional area (CSA; FE) and FAP abundance (F) in the experiment shown in (E). Statistics: two-way Anova: *P < 0.05; **P < 0.01; ***P < 0.001. **G**) Representative confocal images of PDGFRα (green), γH2AX (red), and DAPI (blue) in TA cryosections from Prdm16^+/+^ and Prdm16^FAPscKO^ mice under basal (−CTX) and regenerative (+CTX, 14 dpi) conditions. Scale bar,5 μm. **H)** Quantification of γH2AX-positive cells within the PDGFRα+ FAP compartment. Statistics: two-way Anova: ***P < 0.001. **I)** Heatmap showing normalized enrichment scores (NES) for MSigDB Hallmark gene sets significantly enriched in FAPs^Prdm16cKO^ versus FAPs^+/+^ isolated from uninjured muscles of mice treated as in (A). FDR < 0.01, indicated by asterisks. n = 3 FAPs^+/+^ n = 2 FAPs^Prdm16cKO^ biological replicates. **J)** GSEA enrichment plot showing the running enrichment score (top), gene position within the ranked gene list (barcode plot, middle), and the ranking metric distribution (bottom) for the SenMayo senescence-associated gene set (Saul et al., 2022) and the MSigDB Hallmark TNFα/NF-κB signaling gene set (right) in long-term FAPs^Prdm16cKO^ versus FAPs^+/+^ from uninjured muscle. SenMayo: NES = +1.79, adjusted P = 3.27 × 10⁻⁴ (n=92 genes); TNFα/NF-κB: NES = +3.44, adjusted P = 1.02 × 10⁻^41^ (n=176 genes). **K)** GSEA enrichment plots showing enrichment, in long-term FAPs^Prdm16cKO^ versus FAPs^+/+^ from uninjured muscle, of genes up-regulated in aged versus young wild-type FAPs from two independent datasets: GSE196611 (28-month-old versus young mice; Moiseeva et al., 2023; left; NES = +2.55, adjusted P = 9,40 × 10⁻²7, n=424 genes) and GSE171794 (aged versus young mice; Lazure et al., 2023; right; NES = +2.55, adjusted P = 4,14 × 10⁻¹^6^, n=203 genes). Both reference datasets derive from FACS-purified FAPs of resting, uninjured muscle.

Prdm16^FAPscKO^ mice exhibited reduced survival compared with Prdm16^+/+^ (**Fig. 6b**), together with a progressive decline in body weight over the course of the observation period (**Fig. 6c**). Notably, this systemic phenotype was already evident prior to any injury challenge, indicating that likely it arises independently of the acute, proliferation dependent FAP defects described above (**Fig. 1-3**). This was accompanied by a proportional, non-significant reduction in tibialis anterior, white adipose (WAT) and brown adipose tissue (BAT) mass once normalized to body weight (**Extended fig. 6a-c**). By contrast, histological analysis revealed a decrease in myofiber cross-sectional area in Prdm16^FAPscKO^ muscles, which was already detectable under basal conditions and became more pronounced following CTX-induced injury (**Fig. 6d,e**). Thus, long-term Prdm16 loss in FAPs compromised both the maintenance of muscle mass and the restoration of myofiber size during regeneration, independently of the animals’ systemic decline. The impairment in muscle homeostasis was accompanied by a marked contraction of the FAP compartment. The number of FAPs was reduced in Prdm16^FAPscKO^ muscles even in the absence of injury and remained significantly lower following CTX treatment (**Fig. 6f**). This long-term depletion was consistent with the progressive loss of Prdm16-deficient FAPs observed following repeated regenerative activation and suggested that mitotic and genomic instability ultimately reduced the capacity of these cells to persist within the muscle interstitium.

We next examined whether the residual FAPs retained evidence of genomic stress. Immunofluorescence analysis revealed a significant increase in the proportion of PDGFRα+ cells positive for γH2AX in Prdm16^FAPscKO^ muscles (**Fig. 6g,h**). Unlike the earlier time points, at which the DNA-damage phenotype was primarily exposed by proliferative activation, increased γH2AX positivity was now also detectable in uninjured muscles. Nevertheless, the effect was substantially more pronounced following CTX injury, indicating that regenerative activation continued to exacerbate the underlying genomic instability of Prdm16-deficient FAPs.

Next, to define the molecular consequences of sustained Prdm16 loss in FAPs, we performed transcriptomic profiling of the long-term residual FAP population (**Fig. 6i,j**). Long-term Prdm16-deficient FAPs displayed a distinct damage-associated transcriptional state, with gene-set enrichment analysis revealing strong enrichment of TNFα/NF-κB and inflammatory-response programs, together with IL6/JAK/STAT3, p53, reactive oxygen species and apoptosis-associated signatures (**Fig. 6i**). Among these, we further examined TNFα/NF-κB signaling and the SenMayo senescence-associated signature ^48^ (**Fig. 6l**), showing that long-term Prdm16-deficient FAPs acquire a combined inflammatory and senescence-associated transcriptional state. Consistent with this pathway-level reprogramming, analysis of selected core genes emerging from GSEA and differential-expression analyses revealed coordinated induction of p53/checkpoint regulators, NF-κB-responsive inflammatory genes, and senescence-associated secretory factors (**Extended fig. 6d**).

To ask whether prolonged Prdm16 loss drives FAPs towards the state they acquire during physiological aging, we compared the long-term Prdm16-deficient FAP transcriptome with aged-versus-young signatures derived from FACS-purified FAPs of two independent wild-type cohorts (GSE171794 ^22^ and, GSE196611 ^24^, using 28-month-old geriatric mice). Both reference datasets derive from resting, uninjured muscle, so the comparison concerns the steady state of the stromal compartment rather than its response to damage. At the level of individual genes, the two perturbations were concordant in direction: among genes differentially expressed with age (p.adj< 0.05), fold changes in aged versus young FAPs and in *Prdm16*-deficient versus control FAPs correlated positively in both cohorts (Spearman ρ = +0.29, p = 1,7×10⁻^5^⁴, n = 2,786 genes for GSE171794; ρ = +0.29, p = 7,1 ×10⁻^18^, n = 825 genes for GSE196611) (**Extended fig. 6e, f**). As an upper bound against which these values should be read, the two reference datasets were correlated with each other by the identical procedure, giving ρ = +0.45 over the gene set of panel E and ρ = +0.73 over that of panel F. Among the genes reaching significance in both the reference dataset and the Prdm16 cKO comparison, the majority changed in the same direction (62 of 79, *P* = 3.6 × 10⁻⁷, and 31 of 36, *P* = 1.3 × 10⁻⁵, respectively). Consistently, genes up-regulated in aged FAPs were significantly enriched among genes induced in *Prdm16*-deficient FAPs in both cohorts (**Fig. 6k**), indicating that sustained Prdm16 loss drives FAPs towards a transcriptional state that partially overlaps with that acquired during physiological aging.

Together, these findings indicate that the consequences of Prdm16 loss extend well beyond the acute defects in cell division. Repeated proliferative challenge progressively translates mitotic and genomic instability into persistent DNA-damage signaling, chronic inflammatory and senescence-associated reprogramming, and attrition of the FAP pool, ultimately compromising long-term muscle homeostasis and regenerative capacity.

### FAP dysfunction underlies impaired muscle regeneration of Prdm16^FAPscKO^ mice

To directly address this question, we tested whether supplementing the niche with Prdm16-proficient FAPs could restore regenerative capacity in these same aged, systemically Prdm16-deficient hosts. Prdm16^+/+^ and Prdm16^FAPscKO^ mice were aged for 9–10 months following tamoxifen-induced recombination and then subjected to cardiotoxin-induced muscle injury. One day after injury, freshly isolated FAPs^+/+^ were transplanted into the damaged muscles of Prdm16^FAPscKO^ mice, and regeneration was assessed 30 days later (**Fig. 7a**).

**Figure 7.**
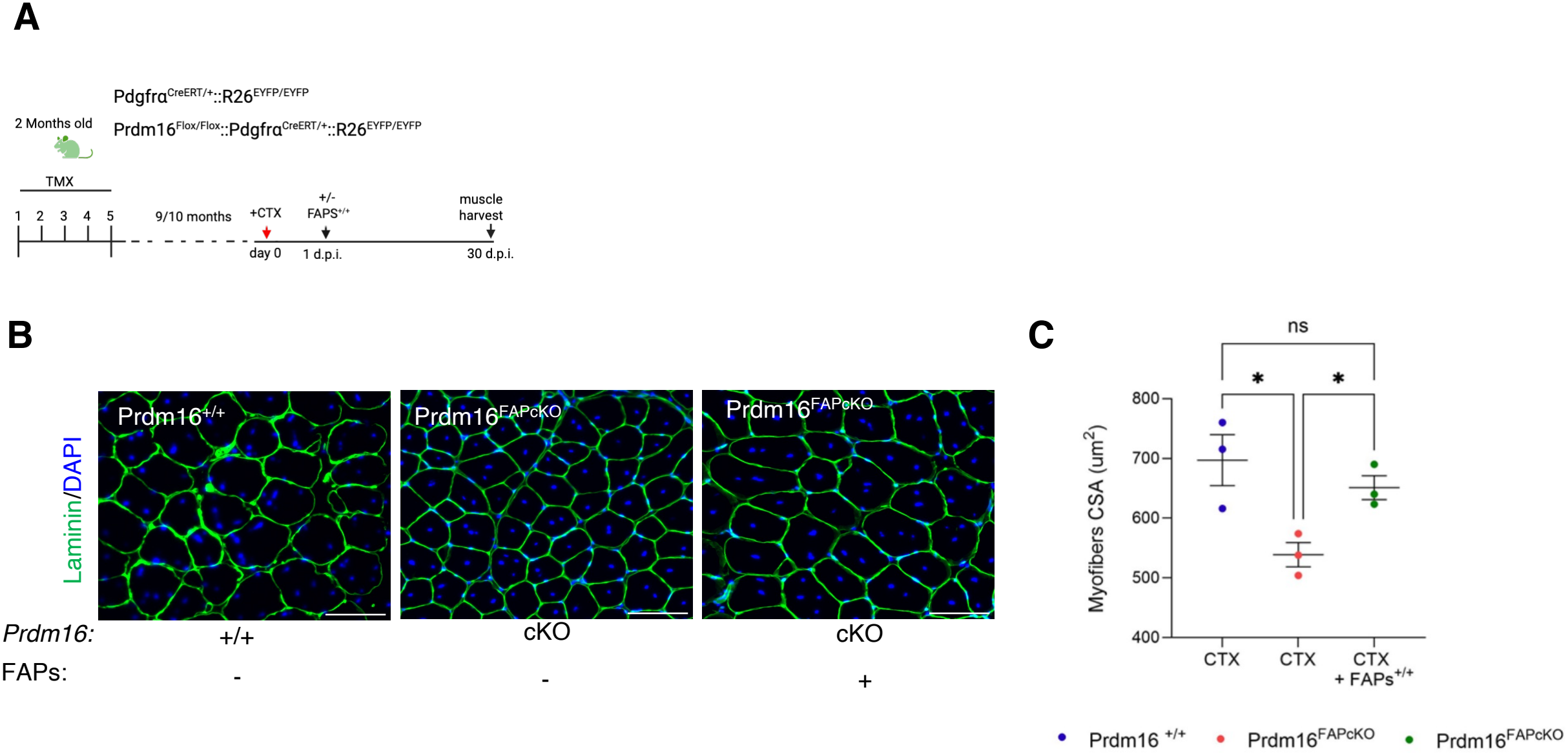
Transplantation of Prdm16-proficient FAPs restores regenerative myofiber growth after prolonged Prdm16 deletion. **A)** Schematic overview of the rescue experiment. Prdm16+/+ and Prdm16cKO mice were aged for 9–10 months following tamoxifen-induced recombination and then subjected to cardiotoxin-induced muscle injury. One day after injury, freshly isolated Prdm16-proficient FAPs (FAPs^+/+^) were transplanted into damaged Prdm16cKO muscles, and regeneration was assessed 30 days later. **B)** Representative immunofluorescence images of Laminin (green) and DAPI (blue) on tibialis anterior (TA) cryosections from injured Prdm16+/+, Prdm16cKO, and Prdm16cKO muscles receiving FAPs^+/+^ transplantation. Scale bar, 50 μm. **C)** Quantification of mean myofiber cross-sectional area (CSA) in the experiment shown in (B). Statistical significance was assessed by one-way ANOVA: \**P* < 0.05.

Histological analysis confirmed that regenerated myofibers were significantly smaller in Prdm16^FAPscKO^ muscles than in injured control muscles (**Fig. 7b,c**). Remarkably, transplantation of FAPs^+/+^ significantly increased myofiber cross-sectional area in Prdm16^FAPscKO^ muscles, restoring it to values that were no longer significantly different from those of control mice (**Fig. 7b,c**). Thus, provision of a competent FAP population was sufficient to substantially rescue the long-term regenerative defect caused by Prdm16 deletion.

These findings establish that the reduced myofiber growth in Prdm16^FAPscKO^ muscles is neither an irreversible consequence of myogenic dysfunction nor a downstream effect of the animals’ overall systemic decline as supplying a functionally competent FAP population was sufficient to substantially rescue regeneration in these same aged, systemically Prdm16-deficient hosts. The ability of transplanted Prdm16-proficient FAPs to restore myofiber size further indicates that the Prdm16^FAPscKO^ muscle environment retains the capacity to support effective regeneration when provided with a functionally competent stromal population. Collectively, these results identify preservation of a functional FAP pool as a critical requirement for sustaining muscle regenerative capacity over time.

## Discussion

Our study identifies PRDM16 as a safeguard of the long-term resilience of fibro-adipogenic progenitors by linking nuclear organization to faithful cell division and genome stability. Building on our previous identification of PRDM16 as a regulator of peripheral H3K9me2-marked heterochromatin in FAPs ^5^, we show here that disruption of this architectural function becomes particularly detrimental when FAPs are recruited into proliferation during tissue repair. Prdm16 loss is accompanied by redistribution of peripheral heterochromatin, progressive disruption of nuclear lamina organization and increased nuclear-envelope rupture, together with defective mitotic progression and cytokinesis, chromosome mis-segregation, altered ploidy and micronuclei formation. With time and repeated proliferative challenge, these acute defects translate into persistent DNA-damage signaling, inflammatory and senescence-associated transcriptional reprogramming and attrition of the FAP compartment, ultimately compromising muscle homeostasis and regenerative growth.

The intimate relationship between peripheral chromatin organization, nuclear-envelope integrity and genome stability is increasingly being recognized. Recent work has shown that LBR and LAP2 act as major tethers of peripheral heterochromatin and that their persistent loss causes widespread heterochromatin detachment from the nuclear envelope, altered three-dimensional genome organization, erosion of repressive chromatin features and transcriptional perturbations, including activation of innate immune programs ^13^. Conversely, SETD2 was recently shown to preserve nuclear morphology and genome stability through a non-catalytic SETD2–CDK1–lamin axis required for proper mitotic regulation of the nuclear lamina, further illustrating how chromatin-associated factors can directly influence nuclear-envelope dynamics during cell division ^12^. Although our data do not formally establish that H3K9me2 redistribution is the direct cause of lamina destabilization, the observation that peripheral heterochromatin relocalization precedes overt lamina abnormalities following PRDM16 depletion is consistent with altered chromatin–lamina coupling representing an early vulnerability from which more profound nuclear defects subsequently emerge.

Intriguingly, the relationship between nuclear architecture and chromosome instability may be bidirectional, raising the possibility of a self-reinforcing cycle. Indeed, it has been recently demonstrated that chromosome mis-segregation itself induces rapid changes in heterochromatin organization, nuclear morphology and lamina assembly, activating a p53–p21-dependent nuclear-mechanical checkpoint that culminates in proliferative arrest ^11^, which is relevant to Prdm16-deficient FAPs, where chromosome-segregation and cytokinesis defects are followed by persistent DNA-damage signaling and enrichment of p53-associated programs. More broadly, mitotic errors are increasingly recognized not simply as transient defects in cell division, but as events capable of determining long-lasting post-mitotic cell fates. Depending on their severity and resolution, defective mitoses can result in chromosome missegregation, polyploidization, centrosome abnormalities, senescence, cell death and inflammatory signaling ^14^. Our findings suggest that regenerative proliferation exposes Prdm16-deficient FAPs to several of these outcomes simultaneously, providing a potential explanation for the progressive transition from acute mitotic dysfunction to loss of long-term progenitor competence. Importantly, mitotic errors may also leave a persistent epigenetic memory. Indeed, it has been shown that chromosomes transiently sequestered within micronuclei or chromosome bridges acquire aberrant chromatin states and reduced transcriptional activity, and that altered chromatin accessibility and transcriptional repression can persist even after their reincorporation into a normal daughter nucleus ^49^. These transcriptional defects were closely associated with persistent DNA damage, establishing a direct connection between aberrant nuclear architecture, chromosomal instability and durable epigenetic deregulation. This paradigm is particularly relevant to our observation that Prdm16-deficient FAPs initially develop micronuclei, chromosome abnormalities and nuclear-envelope defects during regenerative proliferation, whereas repeated or prolonged Prdm16 loss is accompanied by persistent DNA-damage signaling and increasingly profound transcriptional reprogramming. In line with this possibility, snATAC-seq of repeatedly injured muscle showed that differentially accessible regions in Prdm16-deficient FAPs and Stem-FAPs were predominantly less accessible than in controls, including regions associated with extracellular matrix organization and, in Stem-FAPs, cytokinesis. Although this loss of accessibility is in the direction expected from the persistent chromatin repression described after micronuclear transit, our experiments do not establish that micronuclear transit directly accounts for the long-term transcriptional changes in Prdm16-deficient FAPs. However, they raise the possibility that mitotic errors themselves contribute to the progressive erosion of the epigenetic and functional state of the FAP compartment.

The phenotype generated by chronic Prdm16 loss further intersects with mechanisms increasingly implicated in physiological and premature aging. Disorganization of heterochromatin is a prominent feature of cellular aging ^15^. Disruption of heterochromatin organization and nuclear lamina can drive premature aging phenotypes in human mesenchymal stem cells ^16,50^, while preservation of peripheral heterochromatin delays senescence ^51^. However, nuclear architecture has been linked to progenitor dysfunction largely through altered transcription, identity and differentiation. Our data point to a complementary route, showing that heterochromatin–lamina organization is required for cell division to be completed correctly during regenerative expansion, thus maintaining progenitor-cell resilience.

In skeletal muscle, the connection between genomic integrity and aging has recently become particularly compelling. The experimental augmentation of mutation burden in muscle progenitor cells is indeed sufficient to impair regeneration and muscle strength, providing direct evidence that genomic instability within a regenerative progenitor population can contribute causally to aging-like tissue dysfunction ^52^. Our findings extend this principle beyond the myogenic compartment, suggesting that preservation of genomic integrity in stromal progenitors is likewise critical for sustaining muscle function over time.

Consistent with this idea, long-term Prdm16-deficient FAPs acquire a prominent damage-associated inflammatory state, characterized by enrichment of TNFα/NF-κB, IL6/JAK/STAT3, p53 and oxidative-stress programs together with a senescence-associated signature. This phenotype closely resonates with the senescent-cell landscape of regenerating skeletal muscle, in which senescent niche populations—including FAPs—were shown to generate an inflammatory and fibrotic environment that inhibits stem-cell proliferation and muscle regeneration, with particularly detrimental consequences in aged muscle ^24^. Our transcriptional data, together with persistent γH2AX signaling and progressive FAP loss, are therefore consistent with the emergence of a chronic damage-associated and senescence-linked state in residual Prdm16-deficient FAPs. Notably, the transcriptome of long-term Prdm16-deficient FAPs is also enriched for genes up-regulated in FAPs from aged wild-type mice ^22,24^, indicating a partial overlap with the aged state.

The inflammatory component of this phenotype also raises the intriguing possibility that disruption of nuclear integrity may alter the signaling properties of FAPs and thereby propagate their cell-intrinsic dysfunction to the surrounding regenerative niche. Both loss of peripheral heterochromatin tethering and stromal nuclear-envelope rupture have been linked to activation of innate immune pathways, including interferon- and cGAS–STING-associated responses ^53^. In our system, however, the transcriptional response is dominated by TNFα/NF-κB and IL6/JAK/STAT3-associated inflammatory programs rather than by a canonical interferon-effector response. Thus, although nuclear rupture and micronuclei formation provide plausible substrates for cytosolic DNA sensing, whether cGAS–STING or other innate immune pathways directly contribute to the inflammatory phenotype of Prdm16-deficient FAPs remains to be established. Determining how nuclear damage is converted into altered stromal signaling will be an important direction for future studies.

A relevant caveat concerns the specificity of the genetic strategy used to achieve FAP-restricted *Prdm16* deletion. As no Cre driver currently permits recombination exclusively in FAPs, *Pdgfrα-CreERT* also recombines in other PDGFRα-expressing mesenchymal populations throughout the organism. Consistent with this, Prdm16^FAPscKO^ mice displayed reduced survival and a progressive decline in body weight that was already evident prior to any regenerative challenge, indicating that this systemic phenotype arises independently of the acute, proliferation-dependent FAP defects described above. Notably, muscle, white adipose and brown adipose tissue mass were all reduced in proportion to this overall decline in body size, and none of these differences remained significant after normalization to body weight, arguing against a tissue-specific origin and instead suggesting a generalized consequence of the non-restricted deletion strategy used here. Critically, this does not undermine our conclusions regarding FAP-intrinsic control of muscle regeneration: myofiber cross-sectional area — a cell-intrinsic measure independent of overall body size — was reduced in Prdm16^FAPscKO^ muscle irrespective of normalization, and transplantation of Prdm16-proficient FAPs into these same aged, systemically Prdm16-deficient hosts was sufficient to restore myofiber growth, directly demonstrating that the muscle regenerative deficit is determined locally by the FAP compartment itself, independent of the animals’ systemic state. An open question raised by this specificity consideration is whether PRDM16 similarly safeguards nuclear architecture and mitotic fidelity in other PDGFRα+ mesenchymal progenitor populations, such as adipose progenitors, where PRDM16 is best known for its canonical role in brown/beige adipocyte differentiation and thermogenic function ^54–56^. Testing whether the same nuclear and mitotic defects described here in FAPs also occur in adipose progenitors upon Prdm16 loss represents an important direction for future work.

More broadly, our findings reinforce the concept that the age-dependent decline in skeletal-muscle regeneration cannot be explained solely by intrinsic deterioration of muscle stem cells. The surrounding niche exerts a profound influence on MuSC state: exposure of aged MuSCs to a young environment can reverse a substantial fraction of age-associated transcriptional alterations ^22^, while age-dependent changes in FAP-derived signals, including loss of WISP1, impair MuSC function and can be rescued by restoring a young FAP environment ^57^. Notably, genes linked to closing peaks in Prdm16-deficient FAPs and Stem-FAPs were enriched for extracellular matrix organization, a process that is also broadly down-regulated with age in skeletal muscle ^58^, suggesting that erosion of FAP matrix output may be shared between aged and Prdm16-deficient stroma, a link that remains to be tested directly. Nonetheless, in this context, the ability of transplanted Prdm16-proficient FAPs to restore regenerative myofiber growth in Prdm16cKO muscles provides functional evidence that deterioration of the stromal compartment substantially contributes to the tissue-level phenotype. Thus, maintaining FAP resilience is not simply required to preserve FAP abundance or identity, but appears essential for sustaining the regenerative competence of the muscle niche as a whole. Our findings also add to emerging evidence that nuclear dysfunction specifically within stromal cells can be sufficient to undermine tissue homeostasis ^59^. Together with our results, these findings support a broader principle whereby stromal nuclear integrity is an active determinant of tissue longevity and regenerative competence rather than simply a passive casualty of aging. Our study extends this concept to the skeletal-muscle regenerative niche and identifies PRDM16-dependent preservation of the chromatin–lamina interface and mitotic fidelity as an additional mechanism through which stromal progenitor resilience is maintained.

## ACKNOWLEDGMENTS

We thank all members of the C.M. laboratory for constant discussion. We thank the Developmental Studies Hybridoma Bank (DSHB) for antibodies. The C.M. laboratory is supported by the Italian Foundation for Cancer Research (AIRC) (Investigator Grant no. 27532), the Muscular Dystrophy Association (MDA) (Grant no. 96405), AFM-Téléthon (Grants no. 24349 and 30755), and the Pasteur Institute-Fondazione Cenci Bolognetti. F.P. was supported by an AIRC fellowship for Italy (ID 29699-2023). Parts of microscopy experiments were performed at the IBPM Nikon Reference Center.

## AUTHOR CONTRIBUTIONS

Conceptualization, C.M.; Methodology, A.G., C.M.; Investigation, A.G., A.M., V.F., E.S., V.B.; FACS analysis and sorting, G.P.; Formal Analysis, A.G., A.M.; Bioinformatic Analysis, E.S., V.L.; Resources, G.G., F.P. M.F. F.D.N, F.G; Writing – Original Draft, C.M.; Writing – Review & Editing, A.G., A.M, V.F., E.S., C.M.; Supervision, C.M.; Funding Acquisition, C.M.

## MATERIALS AND METHODS

### Animal studies

All animal procedures were approved by the Institutional Animal Care and Use Committee of Department of Biology and Biotechnology of University Sapienza and were communicated to the Italian Ministry of Health and local authorities according to Italian law. These following mouse lines were used in this study, all purchased by the Jackson Laboratory: B6.129-Prdm16tm1.1Brsp/J (stock no. 024992), B6.129X1-Gt(ROSA)26Sortm1(EYFP)Cos/J (stock no. 006148), and B6N.Cg-Tg(PDGFRcre/ERT) 467Dbe/J (stock no. 018280). Mice were housed and maintained on a 12-hour light/12-hour dark cycle at constant temperature (22° ± 2°C), with a humidity between 50 and 60%, in animal cages with maximum five animals. Food and water were available ad libitum. For muscle regeneration experiments, mice were anesthetized, and muscle injury was induced by intramuscular injection of CTX (Laxotan; 20 μg/ml) dissolved in saline solution. To conditionally induce Cre recombinase in vivo, we intraperitoneally injected TMX (80 mg/kg per die) with the experimental scheme indicated in figure legends.

For transplantation experiments, long-term Prdm16 depleted mice (9 months) were anesthetized via isoflurane inhalation and received intramuscular injections into the tibialis anterior (TA) of 10 µL of CTX (20 µg/ml) for local tissue injury. FAPs were isolated from skeletal muscle of Prdm16^+/+^ mice by fluorescence-activated cell sorting (FACS). Following isolation, cells were washed with sterile PBS and resuspended at the desired concentration for transplantation. For intramuscular transplantation, 10,000 freshly isolated FAPs were injected into the TA muscle of recipient mice. Muscles were collected 30 days following transplantation and processed for histological and immunofluorescence analyses.

### Cell preparation and fluorescence-activated cell sorting

Cell isolation and labeling were essentially performed as described in ^5,60^. Briefly, whole lower hindlimb muscles were carefully isolated, minced, and digested in phosphate-buffered saline (PBS) (Sigma-Aldrich) supplemented with Dispase II (2.4 U/ml; Roche), Collagenase A (2 mg/ml; Roche), 0.4 mM CaCl2, 5 mM MgCl2, and deoxyribonuclease I (DNase I) (10 μg/ml; Roche) for 45 minutes at 37°C under agitation. Muscle slurries were passed 10 times through a 20-gauge syringe (BD Biosciences). Cell suspension was obtained after two successive cell strainer filtrations (100 and 40 µm) with washing buffer [Hanks’ balanced salt solution with 0.2% bovine serum albumin (BSA; Sigma-Aldrich), and 1% penicillin-streptomycin]. Single-cell suspension was stained with Fixable Viability Staining 780 (FVS780) to exclude dead cells and MuSC and linage were excluded by gating out α7integrin/CD45/CD31/Ter119 positive cells prior to fibro-adipogenicprogenitors (FAPs) sorting as Sca+/YFP+ cells, according to the experimental panel design. Cells were sorted using the FACSAriaIII (Becton Dickinson, BD Biosciences) equipped with 488-, 561-, and 633-nm laser and the FACSDiva software (BD Biosciences, version 6.1.3). Data were analyzed using the FlowJo software (Becton Dickinson, version 10.10.0). Briefly, cells were first gated based on morphology, using forward versus side scatter area parameter, followed by doublet exclusion with morphology parameter area versus width. Starting from the lineage-negative cells (CD45/CD31/Ter119 PE−), the subsets of α7integrin-Sca1+/YFP+ cells were purified. To reduce stress, cells were isolated under gentle conditions using a ceramic nozzle with a size of 100 μm, a low sheath pressure of 1,39 kgf/cm2 that maintain the sample pressure at 1,33 kgf/cm2 and a maximum acquisition rate of 3000 events/s. Cells were collected in 5-ml polypropylene tubes. Following isolation, an aliquot of each tube of the sorted cells was evaluated for purity at the same instrument resulting in an enrichment of >98 to 99% for each sample. The following antibodies were used for staining: Fixable Viability Staining 780 (BD Horizon; 1:1000), CD45/CD31/Ter119 V450-PB (ThermoFisher; 1:50), Sca1-PE (ThermoFisher; 1:150), and α7integrin APC Vio770 (UBC AbLab; 1:500).

### Cell culture

Freshly sorted cells were plated on ECM gel–coated dishes (1 mg/ml) in Cyto-Grow (Resnova) complete medium as a growth medium (GM) and cultured for 5-7 days in incubator at 37°C and 5% CO2.

RPE1 cells were cultured on apyrogenic polystyrene dish (Corning) in DMEM F-12 medium (Sigma-Aldrich) added with 10% Fetal Bovine Serum (Sigma-Aldrich) and maintained in incubator at 37°C and CO2 at 5%

### Quantitative reverse transcription polymerase chain reaction

Total RNA was extracted with TRI Reagent (Sigma-Aldrich), and 0.5 to 1 μg was retrotranscribed using the High-Capacity Reverse Transcription Kit (Applied Biosystems). qRT-PCR was performed on a StepOnePlus instrument (Applied Biosystem) using SYBR Green Master Mix (Applied Biosystems) following the manufacturer’s indications. qRT-PCR data were analyzed according to the 2-ΔΔCt method using glyceraldehyde-3-phosphate dehydrogenase (Gapdh) levels as a reference control gene. Data are presented as mean of log2 fold changes. Primers sequences: mPrdm16 (FW: *CAGCACGGTGAAGCCATTC*; Rev: *GCGTGCATCCGCTTGTG*); mGapdh (FW: *CACCATCTTCCAGGAGCGAG*; Rev: *CCTTCTCCATGGTGGTGAA*); hPRDM16 (FW: *TCCTGAAGACATTCCGATCC*; Rev: *CACTTCCACGTCCGTCAGTA*); hGAPDH (FW: *TCTGGTAAAGTGGATATTGTTGCC*; Rev: *CAAGCTTCCCGTTCTCAGCC*).

### Immunofluorescence

For immunofluorescence, cells (FAPs and RPE1) were fixed with 4% PFA in PBS for 20 min at room temperature and permeabilized with 0.5% Triton X-100 in PBS, and unspecific signals were blocked with 4% BSA in PBS for 1 hour at room temperature. Primary antibodies were diluted in blocking solution and incubated overnight at 4°C. Cells were stained with appropriate secondary antibodies coupled to Alexa Fluor 488 or 594 (Thermo Fisher Scientific) for 1 hour at room temperature and washed in PBS. Nuclei were counterstained with DAPI (Sigma-Aldrich) in PBS, and glasses were mounted in ProLong Diamond Antifade Mountant (Invitrogen). For immunofluorescence on skeletal muscles, TA were excised, fixed in 0.5% PFA for 2 hours at 4°C and cryopreserved with 30% sucrose overnight at 4°C. The day after, muscles were embedded in OCT (optimal cutting temperature medium) (Sakura Finetek), and snap-frozen in liquid nitrogen–cooled isopentane. Muscle transverse cryosections (8-10 μm) were collected using a Leica CM 3050S cryostat, fixed in 4% PFA for 20 min, and permeabilized with 100% methanol for 6 min at −20°C (for PDGFRα) or with 0.1 M Glycine, 0.1% Triton in PBS for 10 min at RT (for YFP). To avoid unspecific binding, muscle sections were first blocked with a solution containing 4% BSA in PBS for 1 hour at room temperature. Immunostaining with primary antibodies was performed overnight at 4°C. Antibody binding was revealed using species-specific secondary antibodies coupled to Alexa Fluor 488 or 594 (Thermo Fisher Scientific), nuclei were counterstained with DAPI (Sigma-Aldrich) in PBS, and glasses were mounted in ProLong Diamond Antifade Mountant (Invitrogen).

Images were acquired on confocal spinning disk microscope (Crest X-Light V3; CrestOptics, Rome, Italy) equipped with the Kinetix sCMOS camera (Teledyne Photometrics; Tucson, AZ, USA), a 60x (oil immersion, N.A. 1.4) objective and CELESTA lasers (Lumencor; Beaverton, OR, USA). Acquisitions were performed along the z-axis for a total range of 1-2 μm, with 0.2 μm z-step and edited using the ImageJ and Fiji software. Images reported in the figures are representative of all examined fields. Super resolution images were acquired using a Nikon Eclipse Ti2 inverted microscope (Nikon Europe B.V., Amsterdam, The Netherlands) equipped with a CrestOptics DeepSIM X-Light super-resolution module (CrestOptics, Rome, Italy), a Lumencor Celesta multi-mode multi-line laser source (Lumencor, Beaverton, OR, USA), and a Teledyne Photometrics Kinetix sCMOS camera (Teledyne Photometrics, Tucson, AZ, USA). The entire setup was controlled via NIS-Elements Microscope Imaging Software (version 6.2.0; Nikon Europe B.V.). Images were acquired using 405, 477, and 546 nm laser excitation lines with appropriate filter sets for DAPI, GFP, and RFP, respectively. Z-stacks were acquired using a 100x/1.45 NA Plan Apochromat λD oil immersion objective with a Z-step size of 0.3 μm. Super-resolution images were reconstructed using the CrestOptics DeepSIM plugin for NIS-Elements and are presented as maximum intensity projections (MIPs).

### FAP Transfection and Live-Cell Imaging

FAPs were transfected with 1 µg of the mCherry reporter plasmid pCDH-cGAS-E225A/D227A-mCherry2-EF1-Puro (Addgene plasmid #132771) using Lipofectamine 2000 (Invitrogen), according to the manufacturer’s instructions. Cells were transfected at approximately 60% confluency 2-well ibiTreat plates (Ibidi) and maintained in DMEM supplemented with 20% FBS during transfection for 12–14 h at 37°C, according to our adapted protocol. Subsequently, the transfection medium was replaced with Cyto-Grow medium. For live-cell imaging, time-lapse microscopy was initiated 2–3 h after replacement of the transfection medium. Images were acquired by combining DIC and fluorescence microscopy and time-lapse microscopy was initiated 2–3 h after replacement of the transfection medium. All live-cell imaging were acquired at 7-min intervals for 48 h. Cells were maintained at 37°C in a humidified atmosphere containing 5% CO₂ throughout image acquisition.

### Centromeric-FISH on metaphase spreads

Chromosome spreads were obtained from FAPs in culture following 1.5 h incubation with colchicine (100 ng/ml; Sigma–Aldrich) and prepared following standard procedure consisting of treatment with a hypotonic solution (0.8% sodium citrate) for 10 min at RT, followed by fixation in freshly prepared Carnoy solution [3:1 (v/v) methanol/acetic acid]. Cells were then dropped onto slides, air dried, and utilized for immunofluorescence analysis.

Fluorescence in situ hybridization (FISH) was performed using a Cy3-labelled Star*FISH® Mouse Pan-Centromeric Probe (Cambio, UK) according to the manufacturer’s instructions.

Briefly, chromosome preparations were denatured in 70% formamide/2× SSC for 2 min at 70°C, followed by rapid cooling in ice-cold 70% ethanol and dehydration through a graded ethanol series (70%, 90%, and 100%). The Star*FISH probe was denatured separately at 85°C for 10 min and immediately cooled on ice. The probe was then applied to the slides and hybridized for approximately 16 h at 37°C in a humidified chamber. Following hybridization, coverslips were washed in 2× SSC at 37°C and DAPI was used as a counterstain to visualize nuclear/chromosomal DNA. Images were acquired on Axio Observer/Colibri 7 microscope from Zeiss.

### *PRDM16* Gene Silencing via siRNA Transfection

For siRNA-mediated gene silencing of PRDM16 in hTERT-RPE1, cells were seeded into 35-mm dishes and treated upon reaching 60–70% confluence. MISSION® siRNA Universal Negative Control #1 (Merck) was used as a negative control, whereas two custom-designed siRNA targeting PRDM16 (siPRDM16#18, sequence: 5′-*CAGACUUCGAGCUCCGAGA*-3′; and siPRDM16#19 5’-*AAUCUAAGGUGGAAUUAAG*-3’; Sigma-Aldrich) were utilized for knock-down experiments.

Transfection complexes were prepared by incubating 250 µL of Opti-MEM medium (Sigma-Aldrich) with 4 µL of Lipofectamine 2000 (Invitrogen) for each reaction. Concurrently, 250 µL of Opti-MEM was mixed with either 1 µL of 100 µM MISSION® siRNA Universal Negative Control #1 or 1 µL of 100 µM siPRDM16. Following a 10-minute incubation period, the two solutions were combined and added dropwise to the cell culture dishes containing antibiotic-free DMEM-F12 supplemented with 10% FBS. After 24 h, the transfection medium was replaced with a complete DMEM-F12 medium. PRDM16 silencing efficiency was assessed at 72 h post-transfection.

### Cell lysis and immunoblot

Total proteins were prepared by resuspending cells in radioimmunoprecipitation assay buffer: 50 mM tris-HCl (pH 7.4), 150 mM NaCl, 0.1% SDS, 0.5% sodium deoxycholate, 1% NP-40, 1 mM EDTA, and protease and phosphatase inhibitors (Roche). Protein concentration was determined using a BCA (Bicinchoninic acid assay) assay (ThermoFisher Scientific). The cell lysate was denatured at 95°C for 5 min. The cell lysates were resolved by 8% TGX gradient gels (Bio-Rad) and transferred to nitrocellulose membrane (Amersham). Membranes were blocked with 5% nonfat dried milk in tris-buffered saline (TBS) with 0.2% Tween 20 for 1 hour at room temperature and then incubated with primary antibody overnight at 4°C. Primary antibodies used were PRDM16 (ThermoFisher Scientific) 1:100; GAPDH (Sigma-Aldrich) 1:10000. After washing in TBS with 0.2% Tween 20, membranes were incubated with species-specific horseradish peroxidase–conjugated secondary antibodies for 1 hour at room temperature. After washing in TBS with 0.2% Tween 20, blots were developed with Western lightning enhanced chemiluminescence (Thermo Fisher Scientific) and signals detected with ChemiDoc (Bio-Rad).

### Generation of Tet-on-shPRDM16 hTERT-RPE1 line

A specific shPRDM16 sequence (5’-*CCGGGCTTAATTCCACCTTAGATTCCTCGAGGAATCTAAGGTGGAATTAAGCTTTTT*-3’) was cloned into the inducible Tet-on-pLKO vector (Addgene). For lentiviral packaging, HEK293T cells were co-transfected with 400 ng/mL pLKO-shPRDM16, 300 ng/mL pLP1 packaging plasmid, 300 ng/mL pLP2, 200 ng/mL pVSV-G envelope plasmid, and 3 µL/mL Lipofectamine 2000 (Invitrogen). The culture medium was replaced with complete DMEM 24 h after transfection. At 48 h post-transfection, the lentivirus-containing supernatant was harvested, clarified by centrifugation at 1,500 rpm for 10 min, and added to hTERT-RPE1 cell cultures together with 1 µg/mL polybrene (Sigma-Aldrich). After 24 h, the medium was replaced with complete DMEM-F12, and cells were cultured for an additional 2 days before selection. Transduced cells were then selected with 10 µg/mL puromycin. shRNA induction was achieved by treating cells with 10 µg/mL doxycycline, with the medium refreshed every other day to maintain silencing throughout the experiment.

### Flow cytometry analysis

For cell cycle analysis, RPE1shPRDM16 cells treated or not with doxycycline were trypsinized and the resulting cell suspensions were centrifuged for 5 minutes at 500 rpm at 4°C to obtain cell pellets. Pellets were washed once in PBS and then resuspended in PBS containing RNase A and propidium iodide (PI). Samples were incubated for 30 minutes in the dark at room temperature prior the flow cytometry analysis performed at a LSR Fortessa (Becton Dickinson).

### Mitotic synchronization, Live imaging and Holographic Imaging in hTERT-RPE1 cells

To evaluate mitotic progression, hTERT-RPE1 cells carrying the inducible pLKO-Tet-On-shPRDM16 plasmid (treated with or without doxycycline) were synchronized a by overnight treatment with 2 µg/mL RO-3306. The following day, cells were washed with PBS and incubated in fresh medium containing 25 ng/mL nocodazole for 2 h to arrest them in prometaphase. After an additional PBS wash, a mitotic shake-off was performed to isolate prometaphase cells, which were replated in fresh medium. Mitotic exit and cell cycle progression were monitored using a HoloMonitor M4 quantitative phase imaging microscope (Phase Holographic Imaging) equipped with a x10 objective. Time-lapse images were captured every 5 min for 2 h.

To assess defects in cell division during mitotic progression, hTERT-RPE1 cells were subjected to siRNA-mediated silencing of PRDM16 and synchronized as described above. At 40 min after mitotic exit, cells grown on coverslips were fixed and processed for immunofluorescence. Samples were stained with anti-Centromere (CREST, 1:200, Antibodiesinc) and anti-tubulin (1:1000, Sigma) antibodies, and nuclei were counterstained with DAPI.

### RNA sequencing

RNA-sequencing was performed by IGA Technology Services (Figures 3, 5 and 6) or Novogene (Figure 4).

Libraries for RNA-seq shown in Figures 3, 5 and 6 were done with VAHTS Universal v10 RNA-Seq kit. VAHTS mRNA Capture Beads 2.0 (Vazyme, Nanjing, PRC) has been used for library preparation following the manufacturer’s instructions (library type: fr-first strand). For the RNA-seq shown in Figure 4 RNA was amplified with SMART-Seq V4 Ultra Low Input RNA kit for Sequencing (Cat No. 634893) and Library preparation was done with Novogene NGS RNA Library Prep Set kit (PT042)

Libraries were then prepared for sequencing and sequenced on paired-end 150 bp mode on NovaSeq 6000 (Illumina, San Diego, CA). with an average of 78 millions of reads per sample. The resulting raw reads were assessed for quality by FastQC (v.0.12.0, Babraham Institute Cambridge, UK) and preprocessed with fastp v.1.2.0 for adapter trimming and low-quality filtering of the reads. For the data presented in Figures 3, 5 and 6 reads were aligned to the reference Genome assembly version GRCm39 using salmon aligner (v.1.10) (Patro et al., 2017) using a decoy-aware transcriptome index with k-mers of length 31 and normalizing for local GC content. GENCODE Gene Set version M35 was used for gene annotation. Transcripts were merged to genes using Bioconductor R (v.4.3.1) package tximport (v1.28.0)(Soneson et al., 2016). For the data presented in Figures 4, the RNA-seq reads were aligned to the GRCm39 genome using HISAT2 (v2.2.1) ^61^, with default parameters. Read quantification was performed with featureCounts (v2.0.6)^62^. For all the generated count matrices, differential expression analysis was performed with R package DESeq2 v.1.40.2^63^. Variance stabilizing transformation was applied to the count data, followed by principal component analysis on the most variable genes. Significance was tested using the Wald test, with P values adjusted for multiple comparisons via the Benjamini-Hochberg method.

For gene-set enrichment analysis (GSEA) genes were pre-ranked by the DESeq2 Wald statistic (14,638 genes with an assigned symbol and a defined P value) and tested with clusterProfiler v4.14.0 ^64^ using the weighted enrichment statistic (exponent = 1), minimum set size 10, maximum set size 500, eps = 0 and a fixed random seed. P values were estimated with the adaptive multilevel procedure implemented in fgsea v1.32.2 ^65^ and adjusted by the Benjamini-Hochberg method. Hallmark, C2 and Gene Ontology biological-process collections were retrieved with msigdbr v26.1.1 and mapped to mouse Ensembl gene identifiers; the SenMayo signature was taken from SAUL_SEN_MAYO ^48^. All reported normalised enrichment scores derive from a single run over the complete collection of gene sets, because the normalisation depends on which sets are tested together.

Re-analysis of public aged-FAP transcriptomes. Processed data were retrieved from the Gene Expression Omnibus. GSE196611 ^24^comprises bulk RNA-seq of FACS-purified FAPs; the matrix was restricted to the 32 FAP samples and two contrasts were fitted with DESeq2: geriatric (28-month) versus young (3- to 6-month) animals in non-injured contralateral muscle (6 versus 6, design ∼ timepoint + age). GSE171794 ^22^ comprises single-cell RNA-seq of a co-sorted myogenic and stromal fraction from aged (23-month) and young (5-week) animals; the gene matrices of all seven libraries were pooled, cells with fewer than 300 detected genes or more than 15 % mitochondrial reads and genes detected in fewer than five cells were removed, counts were normalised and log-transformed, and cells were clustered with the Leiden algorithm (resolution 0.5) over 30 principal components of 2,000 highly variable genes using Scanpy ^66,67^. Clusters in which Pdgfra was detected in at least 50 % and Ptprc in fewer than 20 % of cells were designated FAPs (8,752 of 20,337 cells) and counts were summed per animal to give pseudobulk profiles, compared between four aged and three young animals (design ∼ age). In every contrast, genes were retained when they reached at least 10 counts in a number of samples equal to the size of the smaller group being compared - 6 of 12 for the geriatric-versus-young contrast (13,221 genes retained). Significance was assessed with a Wald test on the corresponding model coefficient, with P values adjusted by the Benjamini-Hochberg method, and log2 fold changes were regularised with adaptive shrinkage (lfcShrink, type = “ashr”), as for the Prdm16 cKO dataset. For the enrichment analysis in Fig. 6k, the 500 up-regulated genes with the smallest adjusted P value in each reference contrast were used as the gene set.

Cross-dataset concordance: for each reference dataset, genes differentially expressed at adjusted P < 0.05 in that dataset were compared with their Prdm16 cKO fold changes by two-sided Spearman rank correlation. The same procedure applied between the two reference datasets over the identical gene set gives a dataset-versus-dataset ceiling, reported alongside the observed coefficient to indicate the agreement attainable between independent aged-FAP datasets. Directional agreement was assessed among genes significant in both the reference dataset and the Prdm16 cKO comparison with a two-sided binomial test against an equal split. Points falling outside the plotted y-axis range are drawn as downward triangles at the axis limit.

### snATAC-seq library preparation and sequencing

One male Prdm16^+/+^and one female Prdm16^FAPscKO^ mouse were treated according to the experimental scheme described in Figure 4A. Nuclear isolation from skeletal muscle was performed as previously described ^68^ with modifications following 10x Genomics demonstrated protocol for Nuclei Isolation for Single Cell ATAC Sequencing (CG000169, Rev E). In brief, hindlimb muscles were dissected and placed into 1 mL of ice-cold PBS in a 2 mL tube. Then, samples were chopped for 5 min into 2–3 mm pieces in 1 mL of ice-cold NP-40 lysis buffer (10 mM Tris-HCl pH 7.4; 10 mM NaCl; 3mM MgCl2; Nonidet P40 Substitute 0.1%; DTT 1mM) and transferred to 15 mL tubes containing an additional 4 mL of ice-cold NP-40 lysis buffer. After a 5 min incubation on ice with frequent gentle shaking, 9 mL of PBS + 2% BSA was added, and samples were homogenized using a Dounce homogenizer. Homogenized samples were filtered sequentially through 70 µm and 40 µm cell strainers, transferred to a 15 mL tube, and centrifuged for 6 min at 500 × g at 4 °C. Most of the supernatants were removed and 1 mL of fresh PBS + 2% BSA was added. Samples were transferred into clean 1.5 mL DNA LoBind tubes and centrifuged for 6 min at 500 × g at 4 °C. Next, samples were stained with 15 µL 7-AAD Viability Staining Solution (catalog #420404, Biolegend) in 1.5 mL PBS + 2% BSA. 7-AAD⁺ nuclei were sorted and collected into 1.5 mL DNA LoBind tubes containing PBS + 2% BSA. Samples were then centrifuged for 7 min at 500 × g at 4 °C, resuspended in 200 µL of 0.1X Lysis Buffer (10 mM Tris-HCl pH 7.4; 10 mM NaCl; 3mM MgCl2; 1% BSA 1%; DTT 1mM; Tween-20 0.1%; Nonidet P40 Substitute 0.1%; Digitonin 0.01%), and incubated for 2 min on ice. Following, 1.3 mL of Wash Buffer (10 mM Tris-HCl pH 7.4; 10 mM NaCl; 3mM MgCl2; 1% BSA 1%; DTT 1mM; Tween-20 0.1%) was added, and samples were centrifuged for 6 min at 500 × g at 4 °C. Finally, nuclei were resuspended in 50 µL of 1X Nuclei Buffer (provided by 10X Genomics kit). For snATAC-seq library preparation Chromium Next GEM Single Cell ATAC Kit v2 kit (catalog #PN-1000406) and Chromium Next GEM Chip H Single Cell Kit (catalog #PN-1000162) were used. The standard 10X Genomics workflow was followed according to the manufacturer’s protocol (User Guide Rev B). Following library preparation, libraries were sequenced on the Illumina NovaSeq 6000 platform, yielding a mean of 17,125 reads per nucleus for the Prdm16^+/+^ sample and 9,543 reads per nucleus for the Prdm16^FAPscKO^ sample.

### Analysis of snATAC-seq data

Raw sequencing reads from Prdm16^+/+^ and Prdm16^FAPscKO^ snATAC-seq libraries were aligned to the mouse reference genome (GRCm39; Mus musculus) and aggregated using Cell Ranger ATAC software (v2.2.0, 10x Genomics, Pleasanton, CA), with depth-based normalization to equalize sequencing depth across libraries. The aggregated dataset yielded 29,084 cells, with a median of 5,201 high-quality fragments per cell and 40.8% of transposition events within peaks.

Downstream analysis was performed using Signac v1.17.1 and Seurat v5.5.1 packages ^69,70^, with genome annotations from Ensembl release 110 (GRCm39). Nuclei were retained based on quality metrics (unique fragments in peaks > 1,000, TSS enrichment > 2, nucleosome signal < 2, reads in peaks > 20%), followed by doublet removal using scDblFinder ^71^, resulting in a final dataset of 21,269 nuclei (8,236 Prdm16^+/+^; 13,047 Prdm16^FAPscKO^). Dimensionality reduction was performed by TF-IDF normalization followed by latent semantic indexing (LSI) using RunTFIDF, FindTopFeatures (min.cutoff = “q5”), and RunSVD functions. Condition-driven batch effects were corrected by reciprocal LSI integration ^69^-using FindIntegrationAnchors and IntegrateEmbeddings functions. Integration anchors, UMAP visualization, and graph-based cell clustering (Leiden algorithm) were all computed using LSI dimensions 2:30. Gene activity scores were computed over protein-coding gene bodies extended 3 kb upstream, normalized by log-normalization, and used alongside established marker genes for cluster annotation. FAPs and Stem-FAPs were then extracted and sub-clustered independently, following the same TF-IDF/LSI/integration workflow with Leiden clustering at resolution 0.1.

To enable unbiased condition comparisons, nuclei were down sampled within each cell type to equal numbers per condition. Cluster-specific differentially accessible (DA) peaks were identified by logistic regression (FindMarkers function, incorporating total peak counts as a latent variable and setting min.pct = 0.05, logfc.threshold = 0.1). Peaks meeting a significance threshold of p < 0.005 were categorized as “closing” (avg_log2FC < 0) or “opening” (avg_log2FC > 0). Each DA peak was annotated to its nearest gene using ClosestFeature function, retaining only genes within 10 kb to limit assignments to likely regulatory relationships. Gene ontology (GO) enrichment analysis was performed separately on genes linked to opening and closing peaks using clusterProfiler v4.18.4 (Yu et al., 2012; Benjamini–Hochberg correction; q.value < 0.2). Cell-cell communication was inferred using CellChat v2.2.0.9001 ^72^ on gene activity scores. Differential pathway information flow was quantified using rankNet in comparison mode.

### Statistics

All data are represented as means ± SEM. Graphs were created with GraphPad Prism 8, which was used for all statistical tests. The number of replicates (n) and the statistical test applied for each experiment are indicated in the figure legends. The differences were considered statistically significant when P ≤ 0.05 and reported as follows: ****P ≤ 0.0001, ***P ≤ 0.001, **P ≤ 0.01, and *P ≤ 0.05.

---

**Extended Fig.1.**
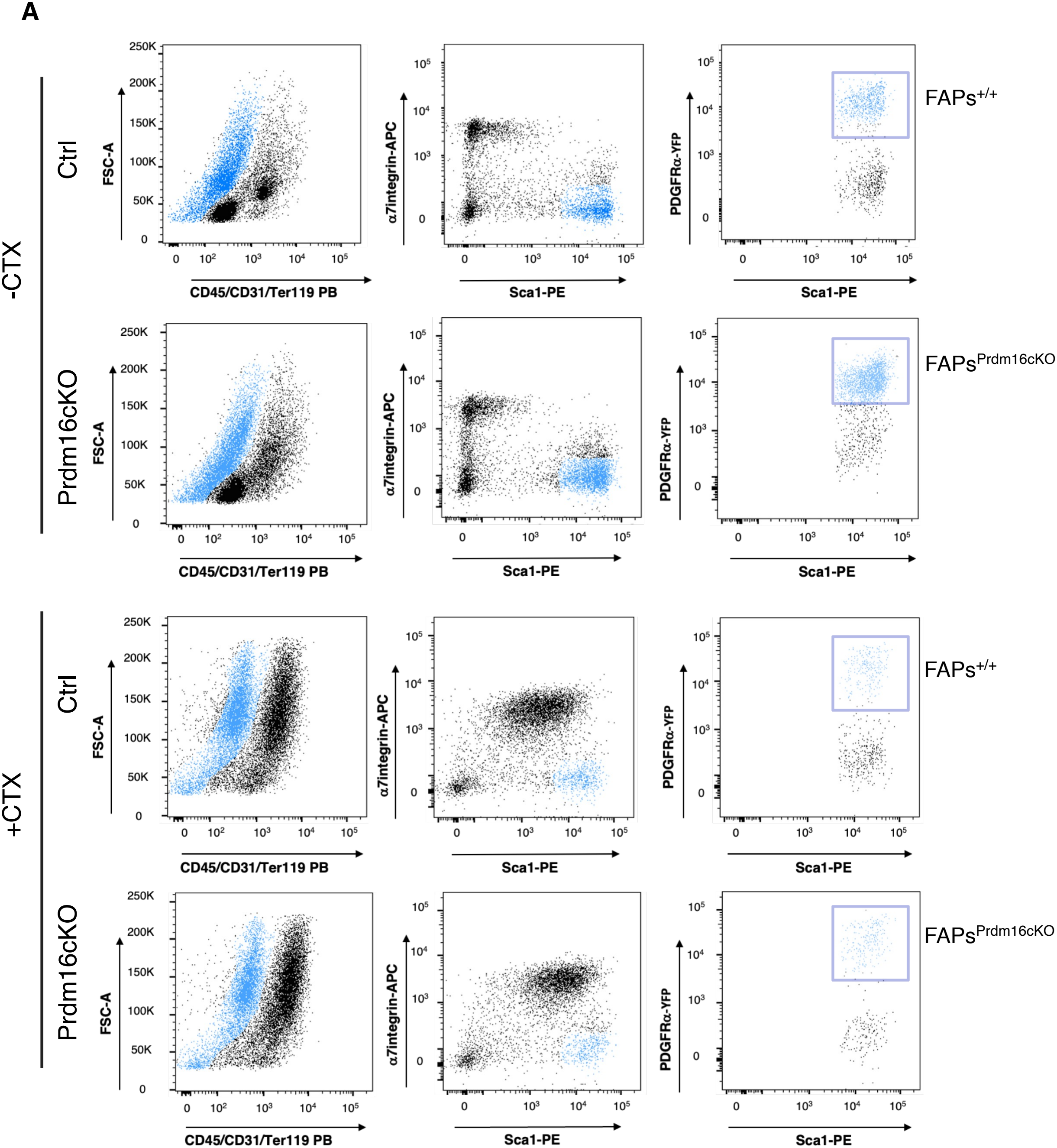
FACS sorting strategy for FAPs isolation from control and Prdm16cKO skeletal muscles. FAPs were isolated from uninjured (−CTX) or regenerating (+CTX, 5 dpi) skeletal muscles of Prdm16+/+ and Prdm16cKO mice. Following exclusion of hematopoietic and endothelial lineage-positive cells (Ter119+, CD45+, CD31+), FAPs were identified within the α7-integrin-negative, Sca1-positive population and subsequently isolated as EYFP positive (PDGFRα+) cells (blue gate).

**Extended Fig.2.**
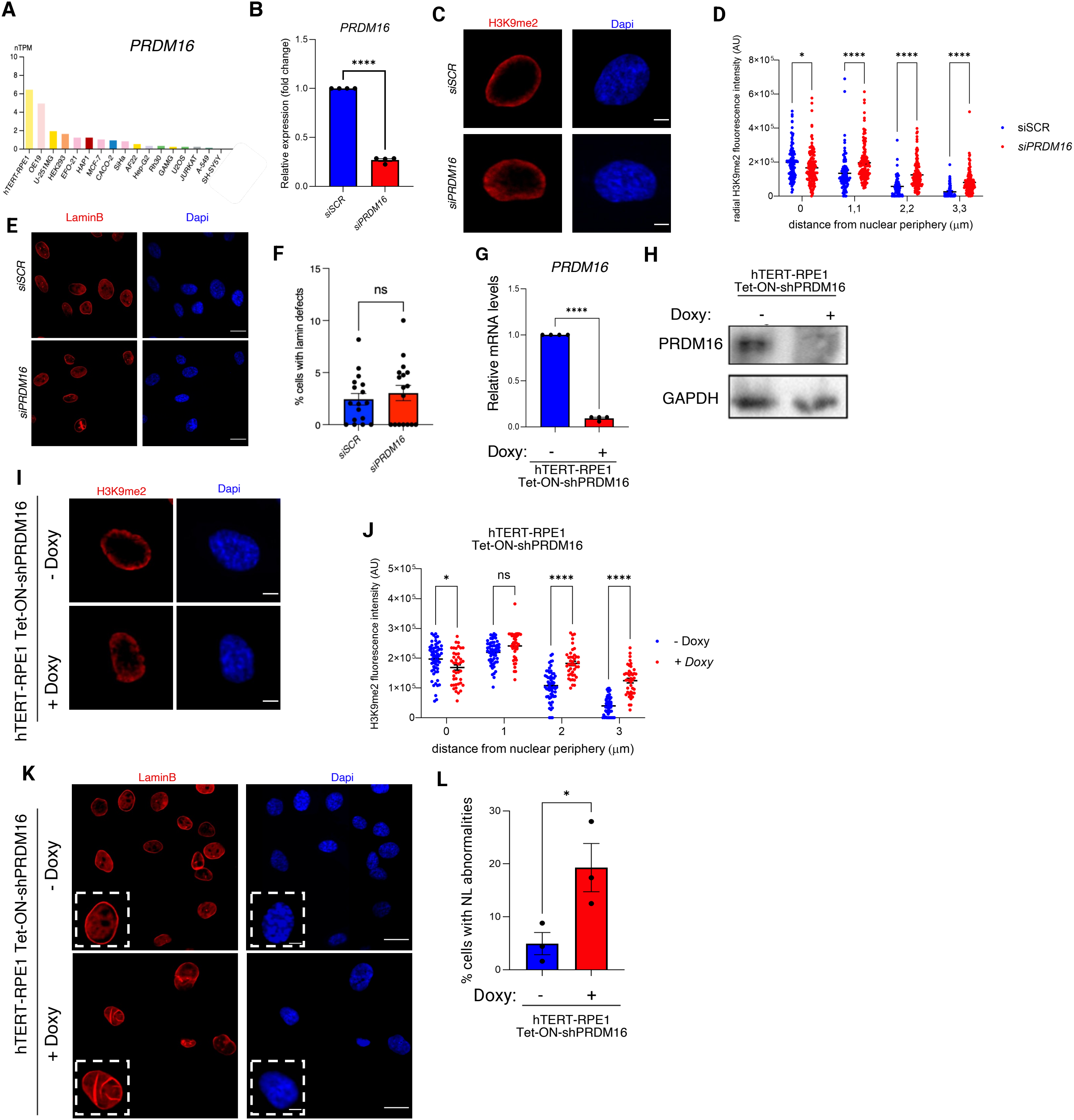
PRDM16 preserves peripheral H3K9me2 organization and nuclear lamina integrity in human RPE1 cells. **A)** PRDM16 expression levels across human cell lines retrieved from the Human Protein Atlas, identifying hTERT-RPE1 cells (RPE1) among the cell lines with the highest PRDM16 expression and supporting their use as an independent human cellular model. **B)** qRT-PCR analysis confirming efficient acute PRDM16 depletion 72 h after siRNA transfection in RPE1 cells (siPRDM16) compared with non-targeting control cells (siSCR). Data are from n= 4 independent biological replicates and are shown as mean ± SEM. Statistical significance was assessed by unpaired t-test; ****P < 0.0001**. C)** Representative immunofluorescence images of H3K9me2 (red) and DAPI (blue) in RPE1 cells 72 h after siRNA-mediated PRDM16 depletion. Scale bar, 5 μm. **D)** Radial quantification of H3K9me2 fluorescence intensity in the experiment shown in (C). Individual cell values were measured across defined distance intervals from the nuclear periphery toward the nuclear interior (0, 1.1, 2.2 and 3.3 μm) in RPE1-siSCR (n = 106) and RPE1-siPRDM16 (n = 139) cells. Statistical significance was assessed by two-way ANOVA: *P < 0.05, ****P < 0.0001. **E-F)** Representative immunofluorescence images of Lamin B (red) and DAPI (blue) in RPE1 cells 72 h after siRNA-mediated PRDM16 depletion (E), and quantification of cells displaying nuclear-lamina abnormalities (F). RPE1-siSCR, n = 889 cells; RPE1-siPRDM16, n = 565 cells. Scale bar, 20 μm. Unpaired t-test; ns P > 0.05 **G)** qRT-PCR analysis of PRDM16 expression after 5 days in the absence (−doxy) or presence (+doxy) of doxycycline. Data are from n= 4 independent biological replicates and are shown as mean ± SEM. Statistical significance was assessed by unpaired t-test: ****P < 0.0001. **H)** Representative western blot confirming reduced PRDM16 protein levels after 5 days of doxycycline treatment in RPE1-shPRDM16 as compared to controls. **I)** Representative immunofluorescence images of H3K9me2 (red) and DAPI (blue) in RPE1-shPRDM16 cells after 5 days with or without doxycycline. Scale bar, 5 μm. **J)** Radial quantification of H3K9me2 fluorescence intensity in the experiment shown in (I). Individual cell values were measured across defined distance intervals from the nuclear periphery toward the nuclear interior (0, 1, 2 and 3 μm) in RPE1-shPRDM16 −doxy (n = 56) and +doxy (n = 42) cells. Statistical significance was assessed by two-way ANOVA: *P < 0.05, ****P < 0.0001**. K-L)** Representative immunofluorescence images of Lamin B (red) and DAPI (blue) in RPE1-shPRDM16 cells after 5 days with or without doxycycline (K), and quantification of cells displaying NL abnormalities (L). Scale bars, 20 μm (main panels) and 5 μm (insets). Data were obtained from n= 3 independent biological replicates and are shown as mean ± SEM; RPE1-shPRDM16 −doxy, n = 966 cells; +doxy, n = 363 cells. Statistical significance was assessed by unpaired t-test: *P < 0.05.

**Extended Fig.3.**
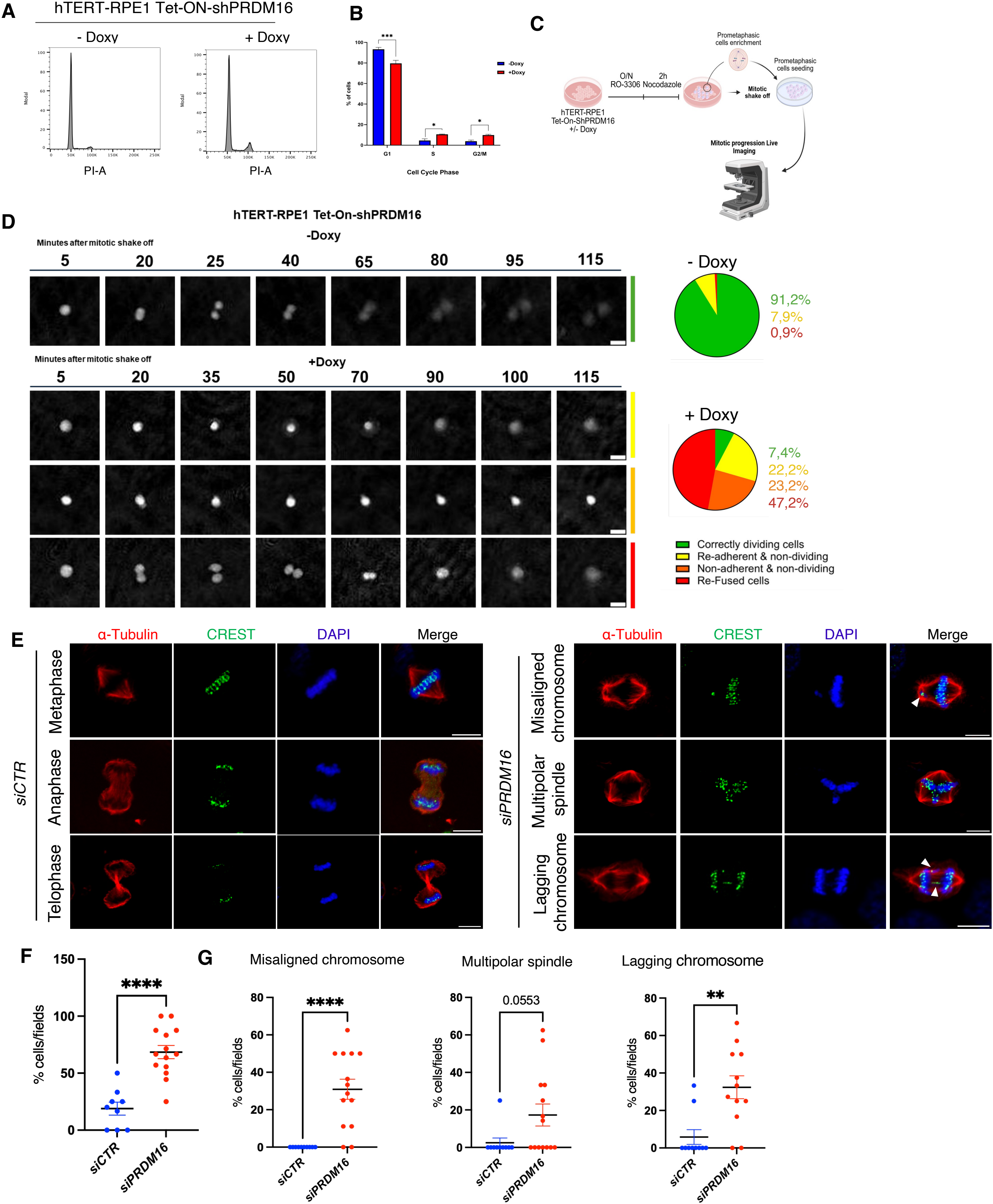
PRDM16 preserves mitotic fidelity in RPE1. **A-B)** Representative cell-cycle profiles of RPE1-shPRDM16 cells cultured for 5 days in the absence (−doxy) or presence (+doxy) of doxycycline to induce PRDM16 depletion (A), with corresponding quantification of G1, S, and G2/M populations (B). Data are from two independent biological replicates and are shown as mean ± SEM. Statistical significance was assessed by two-way ANOVA test: ***P < 0.001, *P < 0.05. **C)** Schematic representation of the experimental workflow used for time-resolved analysis of mitotic progression. RPE1-shPRDM16 cells were cultured for 5 days with or without doxycycline, synchronized, collected by mitotic shake-off, replated, and monitored by live-cell holographic microscopy. **D)** Representative time-lapse sequences of mitotic RPE1-shPRDM16 cells following shake-off (left panels), with corresponding classification of mitotic outcomes (right, pie charts). Representative experiment; RPE1-shPRDM16 −doxy, n = 113 cells; +doxy, n = 108 cells. Scale bar, 20 μm. **E)** Representative images of immunofluorescence for tubulin, CREST and DAPi showing the observed mitotic defects. Scale bar 10um. **F)** Quantification of the percentage of defective mitotic figures following *PRDM16* depletion. Graph show the percentage per field, from n=2 biological replicates. **G)** Quantification of the percentage of cells showing the indicated defect per field. Data derive from n=2 biological replicates. Statistics: F and G, unpaired t-test, ** p= 0,01, **** p<0,0001.

**Extended Fig. 4.**
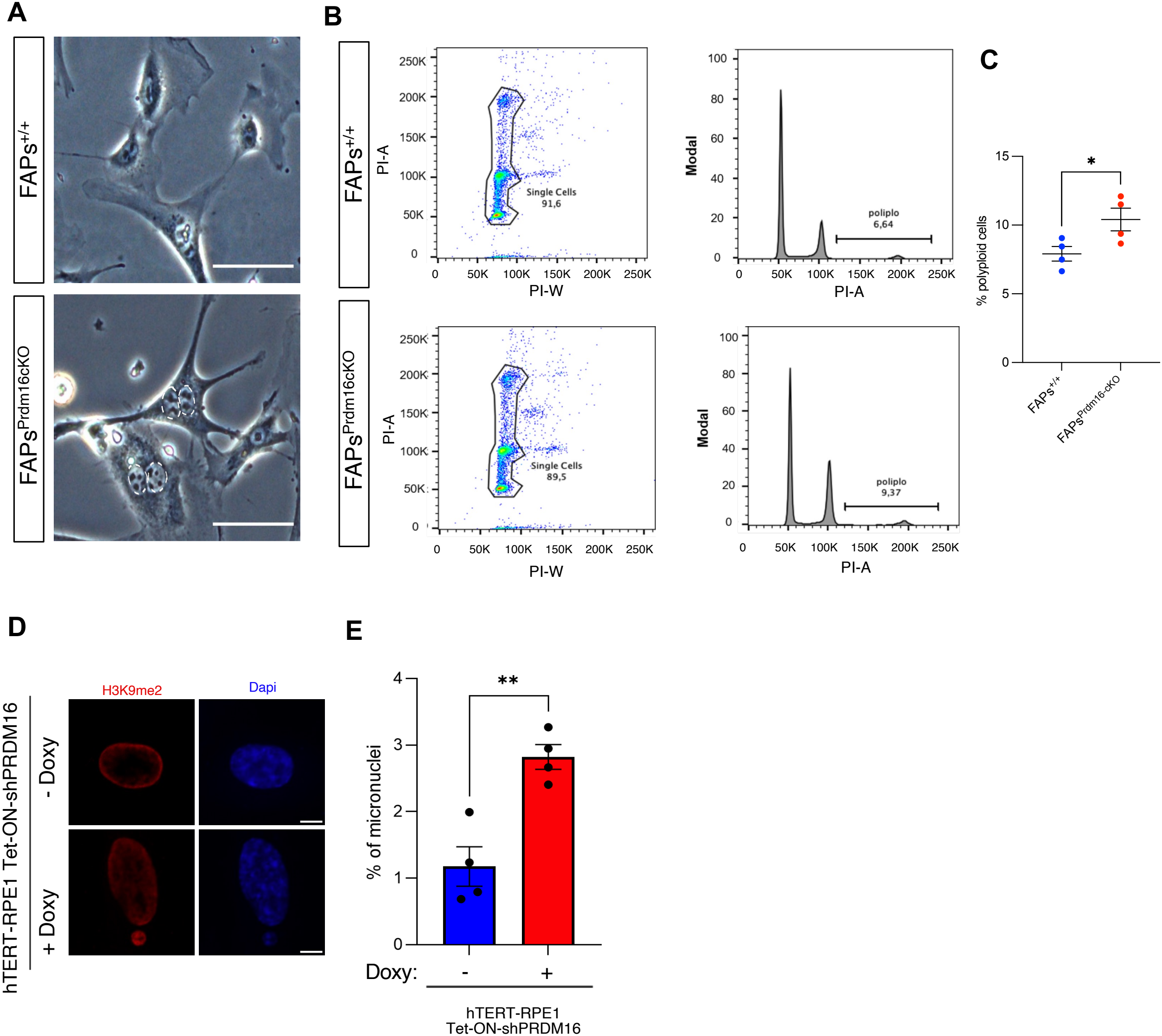
PRDM16 loss promotes polyploidization and genomic instability. **A)** Representative bright-field images of binucleated FAPs^Prdm16cKO^ isolated from regenerating muscles 5 days after cardiotoxin injury (+CTX). Scale bar, 10 μm. **B)** Representative flow-cytometry profiles of DNA content in control and Prdm16-deficient FAPs isolated at 5 dpi. **C)** Quantification of the polyploid population in the experiment shown in (B). Data were obtained from 4 biological replicates and expressed as mean +/- SEM, Statistical significance was assessed by unpaired t-test: *P < 0.05. **D)** Representative immunofluorescence images of H3K9me2 (red) and DAPI (blue) showing micronuclei in RPE1-shPRDM16 cells following PRDM16 depletion (+Doxy). Scale bar, 5 μm. **E)** Quantification of the percentage of nuclei with MN per field. Data are from n= 4 independent biological replicates (-Doxy: n=6341 cells; +Doxy, n=3587 cells) and are shown as mean ± SEM. Statistical significance was assessed by unpaired t-test; ** p<0.01.

**Extended Fig. 5.**
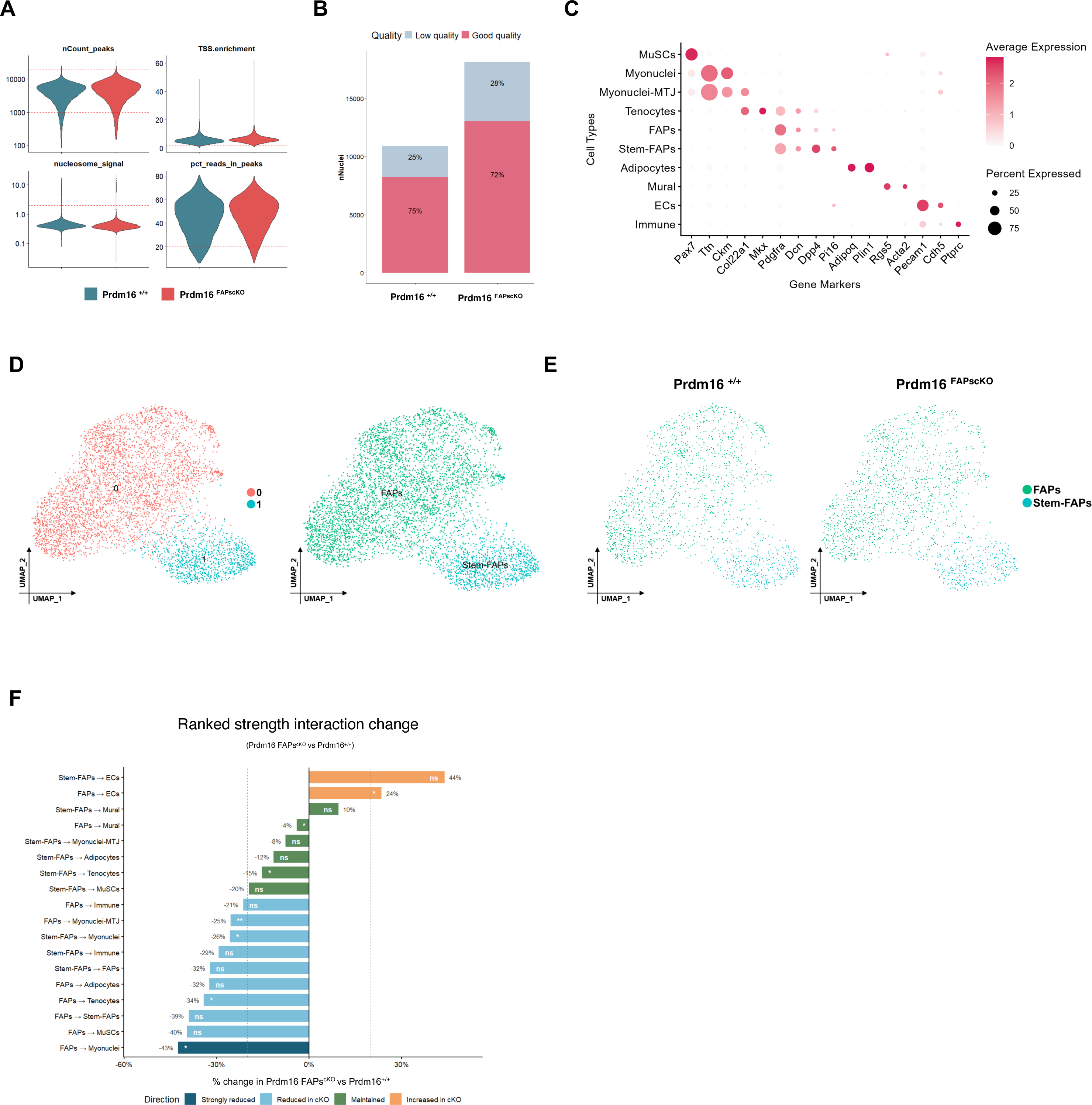
Quality control, cell type annotation and intercellular communication analysis for the snATAC-seq datasets. **A)** Violin plots of key QC metrics — peak count (nCount_peaks), TSS enrichment score, nucleosome signal and fraction of reads in peaks — split by genotype. Dashed red lines indicate filtering thresholds applied to each metric (see Methods). **B)** Stacked bar plot showing the proportion of nuclei passing (Good quality) and failing (Low quality) QC filters per genotype. Percentages are indicated within each bar. **C)** Dot plot of gene activity scores for canonical cell type marker genes across annotated populations. Dot size reflects the percentage of nuclei expressing each marker; colour intensity reflects average gene activity score. **D)** Sub-clustering of the FAP compartment (n = 5704 nuclei, prior to down sampling). Left: UMAP coloured by unsupervised clustering (clusters 0 and 1). Right: cell type labels transferred from the full integrated dataset onto the FAP sub-cluster. The one-to-one correspondence between unbiased clusters and transferred labels (cluster 0 = FAPs, cluster 1 = Stem-FAPs) confirms that sub-clustering independently recovers the same populations defined in the parent dataset. **E)** UMAP of the FAP compartment after down sampling to equal nuclei numbers (n = 1738 nuclei per genotype), split by condition. FAPs and Stem-FAPs are present and spatially preserved in both Prdm16^+/+^ and Prdm16^FAPscKO^. **F)** Ranked percentage change in aggregated CellChat communication probability (Prdm16^FAPscKO vs^ Prdm16^+/+^) for all FAP and Stem-FAP source–target pairs. Bar colour indicates direction and magnitude of change: dark blue = strongly reduced; light blue = reduced; dark green = maintained; orange = increased. Significance stars reflect Wilcoxon tests on individual ligand–receptor pair probabilities (BH-corrected); * p < 0.05, ** p < 0.01, *** p < 0.001, ns = not significant

**Extended Fig. 6.**
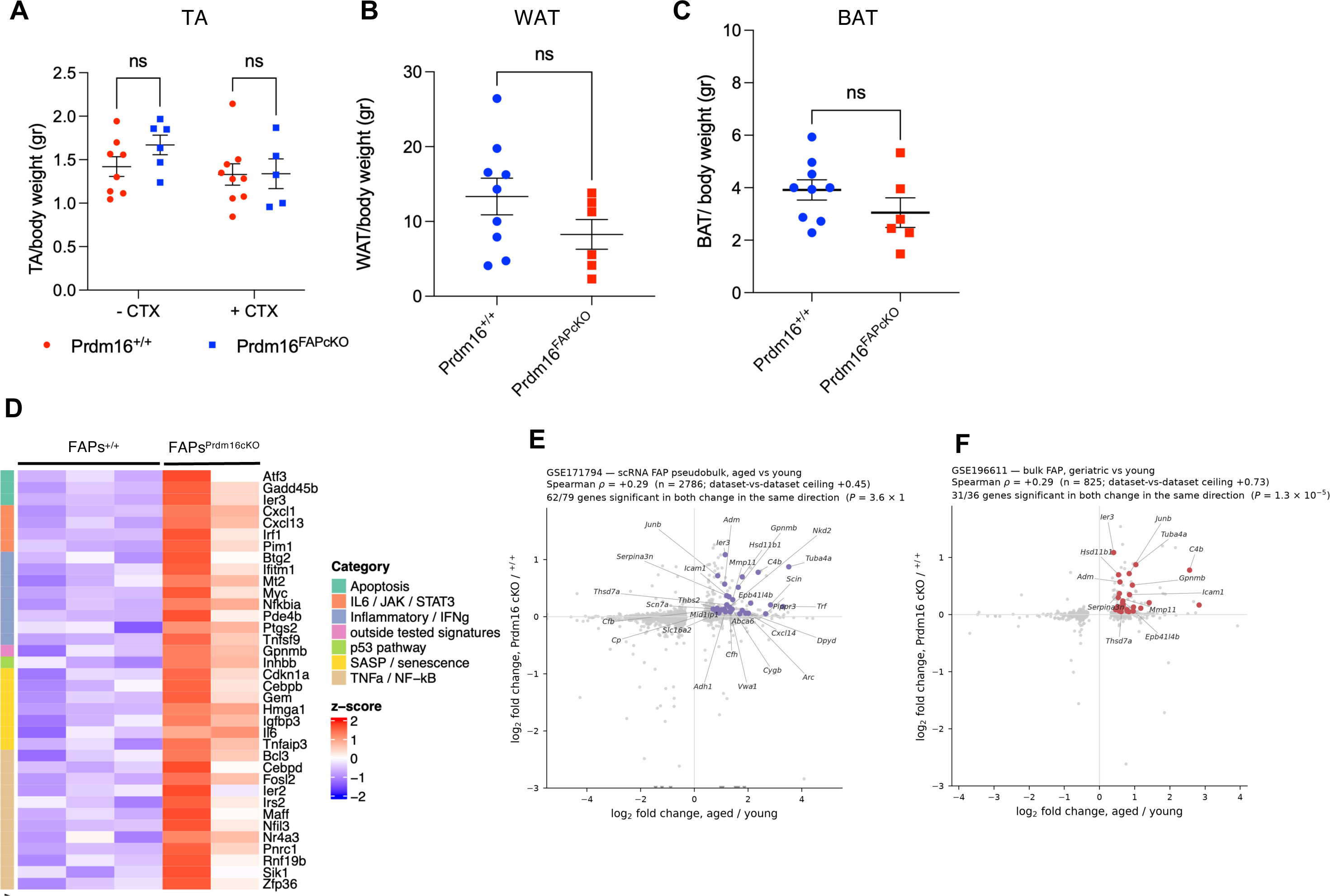
Systemic and molecular consequences of long-term Prdm16 loss in FAPs. **A-C)** Tibialis anterior (TA) (A), white adipose tissue (WAT) (B) and brown adipose tissue (BAT) (B) weights in Prdm16^+/+^ and Prdm16^FAPscKO^ mice at endpoint (9-10 months post-tamoxifen), shown in absolute terms (mg) and normalized to body weight (mg/g). Data are shown as mean ± SEM; statistics: 2-way Anova; B and C: unpaired t-test). ns = not significant. **D)** Heatmap showing row-scaled expression (z-score) of selected genes associated with SASP/senescence, IL6/JAK/STAT3, inflammatory/IFN-γ, TNFα/NF-κB, p53 and apoptotic programs in in FAPs^Prdm16cKO^ versus FAPs^+/+^ isolated from uninjured muscles of mice treated as in (Figure 5A). Right panel shows log2 fold change (FAPs^Prdm16cKO^/FAPs^+/+^) for each gene, with statistical significance indicated**. E, F)** Concordance between the FAPsPrdm16cKO and aged-FAP transcriptomes. Each point is a gene differentially expressed (padj < 0.05) in the reference dataset; x-axis, its aged/young log₂ fold change in that reference; y-axis, its Prdm16cKO/⁺ᐟ⁺ log₂ fold change (3 vs 2 animals). (E) aged vs young FAPs, GSE171794, scRNA-seq pseudobulk, 4 vs 3 animals, n = 2,786 genes; (F) geriatric vs young FAPs from uninjured muscle, GSE196611, bulk RNA-seq, 6 vs 6, n = 825 genes. All log₂ fold changes were estimated with DESeq2 and regularised with adaptive shrinkage (ashr). Coloured points are the 30 genes in the aged-upregulated leading edge of both references, all up in FAPsPrdm16cKO. Headers give the two-sided Spearman ρ, the number of genes, and the dataset-vs-dataset ceiling — the correlation between the two reference datasets over the same genes, computed identically, which bounds what any third dataset could reach (E: ρ = +0.29, p = 1.7e-54, ceiling +0.45; F: ρ = +0.29, p = 7.1e-18, ceiling +0.73). Triangles mark points clipped at the lower y-axis limit (E: 9; F: none).

